# Transmembrane coupling of long acyl chain sphingolipids and PIP2 initiates ITAM-based signaling

**DOI:** 10.64898/2026.12.10.772810

**Authors:** Chunlin Zou, Jie Chen, Jiawei Chen, Hefei Ruan, Cheng Huang, Shuangjing Li, Wei Wang, Jialin Li, Yanni Xu, Tongtao Yue, Yan Shi

## Abstract

Transmembrane signaling is largely mediated by protein receptors, yet non-opsonized particles can induce phosphatidylinositol 4,5-bisphosphate (PIP2) redistribution and immunoreceptor tyrosine-based activation motif (ITAM)-associated phagocytosis. The outer-to-inner leaflet coupling underlying this response remains unclear. Here, we identify acyl-chain-length-dependent interleaflet co-organization between sphingomyelin (SM) and PIP2 and assess its contribution to phagocytosis. In synthetic asymmetric giant unilamellar vesicles, outer-leaflet C24 SM co-organized with inner-leaflet PIP2, whereas C16 SM remained segregated from PIP2; molecular dynamics simulations supported acyl-chain interdigitation as a plausible physical basis. In cells, SM depletion impaired particle-associated PIP2 enrichment and uptake, whereas C24 SM supplementation rescued these defects. Forced SM clustering by NT-Lys-coated particles enhanced Moesin and Syk activation and uptake in a C24 SM-dependent manner, indicating SM-PIP2 coupling involved in non-opsonic phagocytosis. Compared with Fcγ-receptor ligation, engineered lipid coupling-based phagocytic signaling was slower and less robust but engaged overlapping downstream phosphorylation programs. These findings identify long-acyl-chain SM as a determinant of PIP2 organization and phagocytic responses, providing a testable framework for investigating membrane-centered signaling and its possible evolutionary relationship to receptor-mediated immunity.

## Introduction

Transmembrane signaling is crucial from protozoan to metazoan life forms, which takes place in the plasma membrane and is mediated predominantly by protein receptors. During eukaryogenesis (approximately 2 Ga ago), the membrane underwent a marked expansion in surface area ^1^, and acquired sterols through the isoprenoid pathway ^2^, possibly facilitated by increasing oxygen availability^3^. In modern eukaryotic membranes, sphingolipids are enriched in the outer leaflet^4^. Together, these features support leaflet asymmetry and liquid-ordered (Lo) membrane domains, often associated with lipid rafts. As membrane organization can influence protein partitioning, conformation and diffusion, most eukaryotic receptors developed hence forth are set in this environment^5^. This platform is itself an evolutionary selection mechanism for transmembrane proteins^6^.

Most receptor systems diversified through co-evolution with their ligands ^7^. Phagocytosis arose early in eukaryotic history as a means of nutrient acquisition and defense^8^ and was later recognized by Elie Metchnikoff as a foundational cellular immune function^9^. However, certain forms of phagocytosis to some extent do not seem to fully obey the rules of co-evolution as external particles internalized from an unmalleable environment are highly diverse, and some of the targets were made post the industrial revolution (i.e. polystyrene beads), undermining the notion that receptor-ligand co-evolution is the base for its development. Our studies of monosodium urate and alum crystals showed that cholesterol and sphingomyelin (SM) demonstrated binding affinities to these particles^10,11^. Such binding is accompanied by lipid sorting and Syk recruitment, indicating that particle-induced membrane reorganization can engage signaling machinery without canonical opsonin–receptor recognition^12^.

Syk recruitment in modern immune cells is initiated obligatorily by the phosphorylation of ITAM (immune tyrosine-based activation motif, YxxI/Lx [6–12] YxxI/L) downstream of transmembrane immune cell receptors (T cell receptor [TCR], B-cell receptor [BCR], and Fc receptor [FcR])^13^. For non-opsonized solid particles, inner-leaflet phosphatidylinositol 4,5-bisphosphate (PIP2) redistribution can initiate a phagocytic program by recruiting the cryptic ITAM-containing anchor protein Moesin through its FERM domain^14^. However, the mechanism that couples outer-leaflet particle contact or lipid sorting to inner-leaflet PIP2 accumulation remains incompletely defined^15^. Phylogenetic comparisons are compatible with components of phagocytic signaling predating modern immune receptors, but they do not by themselves establish how early membrane-associated signals were transmitted across the bilayer^14^.

At the lipid level, acyl-chain interdigitation is one proposed mechanism of interleaflet coupling ^16^. In an asymmetric system, molecular dynamic simulations suggested that long-chain SMs, such as SM d18:1/24:0, can act as potent mediators of lipid coupling^17^. Experimental studies further showed that outer-leaflet milk SM enriched in C22–C24 species reduced the diffusion of inner-leaflet dioleoyl phosphatidylcholine, whereas brain SM enriched in C18 species had little effect in that system^18^. During cytokinesis, SM was concentrated at the furrow, driving the accumulation of PIP2 in the inner leaflet, and the depletion of SM blocked cell division^19^, indicating that cross membrane coupling between SM and PIP2 is involved in regulations of cellular activities. However, whether long-acyl-chain SM and PIP2 directly interact and whether such co-organization contributes to particle-induced PIP2 redistribution and phagocytic signaling still remain unknown.

Here, we found that SM enriched microdomains gather at particle contact sites, and verified that very long acyl chain-containing SM couples with PIP2 autonomously in a synthetic asymmetric membrane system. This was confirmed by molecular dynamic (MD) simulations, revealing acyl-chain interdigitation as a physical basis. The transbilayer coupling of SM and PIP2 leads to the latter’s accumulation at the sites of particle contact. PIP2 in turn recruits Moesin to initiate ITAM-based phagocytic signaling. Comparing this lipid-based uptake to modern receptor-based phagocytosis, we observed several divergent points of increased robustness as the latter has better utilization of cellular functions dedicated to cytoskeletal organization, motility changes etc. and less dependent on mTOR and microtubule modification. Therefore, lipid coupling-based transmembrane signaling may be an early functional cellular uptake event. As some of the signaling components are shared, whether this primordial cellular function in some ways contributed to our modern day specificity driven, robust receptor driven phagocytosis is an topic of interest.

## Results

### Lipid domains are involved in receptor-independent phagocytosis

Lipid rafts participate in phagocytosis of virus, parasites and particles^20–24^. To verify the role of lipid rafts in receptor-independent phagocytosis, we visualized raft domains with cholera toxin B-subunit (CTxB)^25^, and DiD used to label non-raft regions^26^. We observed that raft domains tended to enrich at sites of contact with naked polystyrene beads in Raw264.7 cells, along with actin-rich phagocytic cups, while DiD did not show enrichment (Figure 1A, Figure S1A). Recognizing that CTxB can polymerize GM1 to form clusters, and to avoid artificial enrichment of rafts, we also labeled rafts by GM1 antibody, which similarly showed a tendency for preferential localization at the bead contact sites (Figure S1B, S1C). As phagocytosis is a self-amplifying event, to address whether raft accumulation is autonomous to the membrane itself, we performed the same assay with HeLa cells (deficient in phagocytosis) and the results were the same. (Figure S1D, S1E). In Hela cells, raft progressively increased around the beads (Figure 1B, 1C, Figure S1F, S1G), suggesting that the membrane attachment is sufficient to trigger cortical cytoskeleton recruitment in the absence of phagocytic signaling. We treated cells with methyl-β-cyclodextrin (MβCD) to remove cholesterol^27,28^ and the phagocytosis efficiency decreased (Figure 1D), suggesting that intact lipid rafts are crucial for this process. This effect was reproduced with the treatment of 3oc and Nystatin, the general lipid raft modifiers inserting into membrane to disrupt rafts^27,29^ (Figure 1D, Figure S1H).

**Figure 1.**
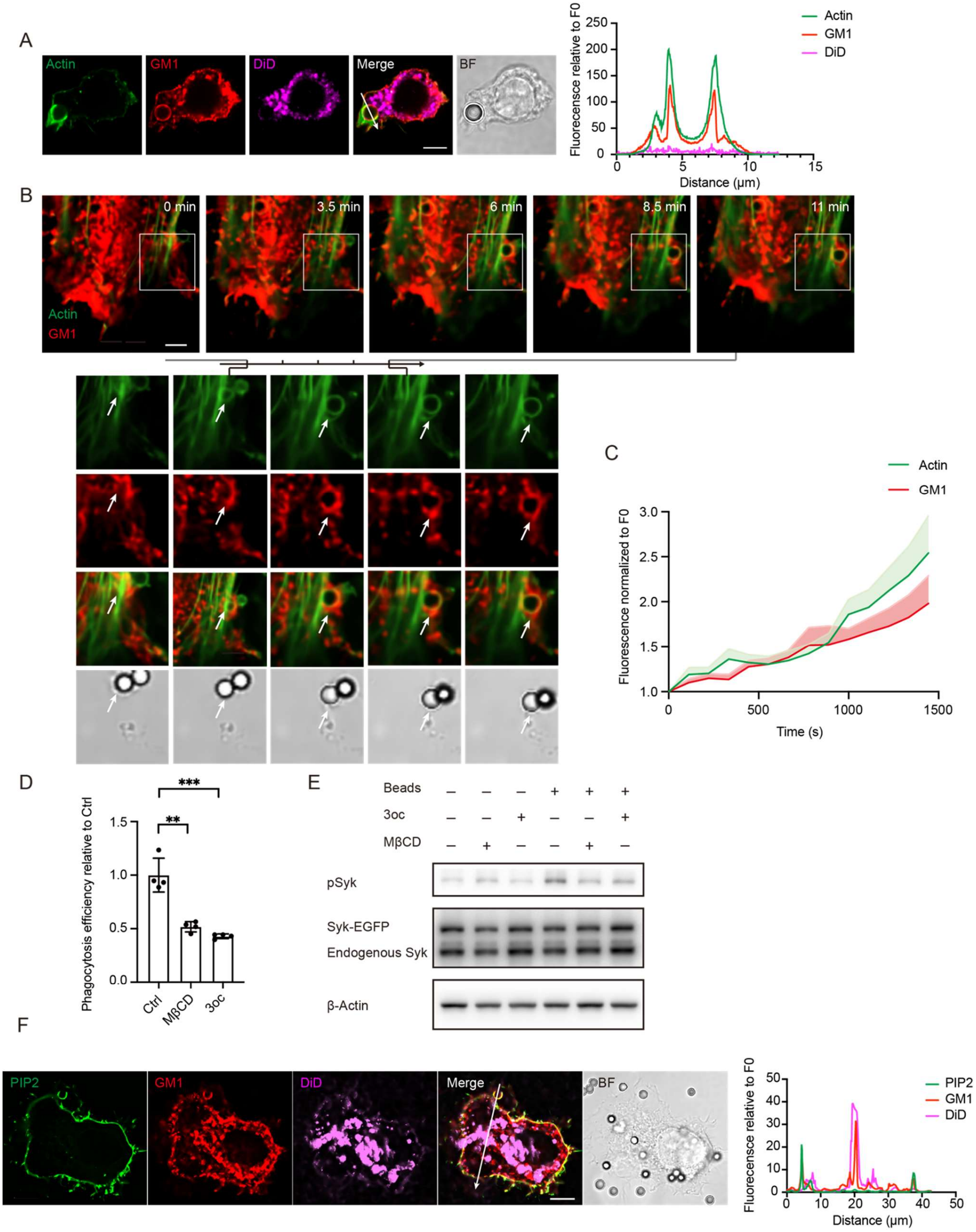
Rafts involve in receptor-independent phagocytosis. A, Lipid rafts and actin were visualized in Raw264.7 cells using cholera toxin B (CTxB) and actin cytoskeleton staining (actin probe) respectively, with DiD as a non-raft lipid marker, followed by incubation with 3 μm polystyrene beads for 15 min. Confocal microscopy was used to capture fluorescence images. Scale bars, 5 μm. Right: Line profiles of fluorescence intensities corresponding to CTxB, actin and DiD along an arrow crossing the indicated phagocytic cups. B, HeLa cells stained with CTxB and actin probe, and time-lapse images were captured via confocal microscopy. Magnified regions of interest were provided at the bottom. Scale bars, 5 μm. C, Normalized mean fluorescence intensity of rafts and actin during bead contact in HeLa cells. Data were presented as mean ± SEM (lighter shading); n = 10 beads. D, Raw264.7 cells were incubated with 3 μm polystyrene beads for 30 min in the presence of 10 mM MβCD or 10 μM 3oC. Phagocytosis efficiency was examined and normalized to the DMSO treated control. n = 3 replicate wells. E, Syk-EGFP expressing Raw264.7 cells were treated with 3 μm polystyrene beads in the presence of 10 mM MβCD or 10 μM 3oC for 30 min, and cell lysates were analyzed by western blot. N = 3 independent experiments. F, HeLa cells expressing PH-EGFP (PIP2) were labeled with CTxB and DiD, and incubated with beads for 30 min. The distribution of PIP2 and lipid rafts was observed using confocal microscopy. Scale bars, 10 μm. Right: Line profiles showing fluorescence intensities of PIP2, lipid rafts and DiD along an arrow crossing the bead. “n” denotes the number of data points in each group, and “N” represents independent experimental repeats. Statistical comparisons: \*\*\**p* < 0.001, \**p* < 0.05, ns *p* > 0.05 (*t*-test).

To establish the connection of lipid binding to receptor-independent phagocytosis, we examined the phosphorylation of Syk upon polystyrene beads binding. MβCD and 3oc treatments reduced Syk phosphorylation (Figure 1E, S1I). These results demonstrated that lipid rafts play a critical regulatory role in ITAM-Syk signaling axis. In addition, as the particle contact-mediated PIP2 accumulation in the inner leaflet is the key initiator that recruits ITAM-containing Moesin^14^, we transfected Raw264.7 cells with a PH-EGFP plasmid to visualize PIP2 and labeled rafts with CTxB. Following the bead incubation, the contact site showed clear enrichment of both PIP2 and rafts (Figure S1J, S1K). To further validate these findings, we examined HeLa cells under the bead stimulation and observed a comparable tendency of co-localization of PIP2 and rafts at bead contact sites (Figure 1F, S1L). In short, in the eukaryotic membrane, solid particle contact appears to preferentially recruit PIP2 across the membrane, and this event can lead to phagocytosis in the presence of Syk in the phagocytes.

### Very long acyl chain-containing SM couples with PIP2

SM is highly enriched in lipid rafts ^30^. Our previous work using atomic force microscopy implicated that sphingomyelin showed significant binding to crystalline surfaces^10,11^. To reveal the potential candidates that may serve as the sensor of solid particles and propagate the signal across the membrane to couple PIP2, we analyzed the species of PC and SM in immune cells based on the data from Cellular Lipids Atlas^31^. Interestingly, SM species with short (C16) and very long (C24) acyl chains are the predominant forms in all immune cells (Figure S2A). For better visualization, we used Ly6C high and low as two populations of phagocytes as the source and selected the d18:1 sphingosine, and plotted the acyl chain by length (Figure 2A). This bifurcated pattern is exactly the same as in ceramides (Cer) (Figure 2B, S2B), the precursor of sphingolipids, suggesting the distribution was a reflection of selective synthesis. In sharp contrast, the peculiar pattern was not seen in PC (Figure 2C, S2C). To confirm this pattern in our system, liquid chromatography coupled with tandem mass spectrometry (LC–MS/MS) of SM and Cer was performed with Raw264.7 cells, and the biased distribution was also evident (Figure S2D). In eukaryotes, the dual peak pattern of SM has been reported^32^. While speculation of their roles varies, very long acyl chain without unsaturated bond-containing lipids are reported to mediate interleaflet coupling by interdigitation ^18,33,34^, the question thus became whether SM present in the lipid rafts can impact PIP2 density across the plasma membrane.

**Figure 2.**
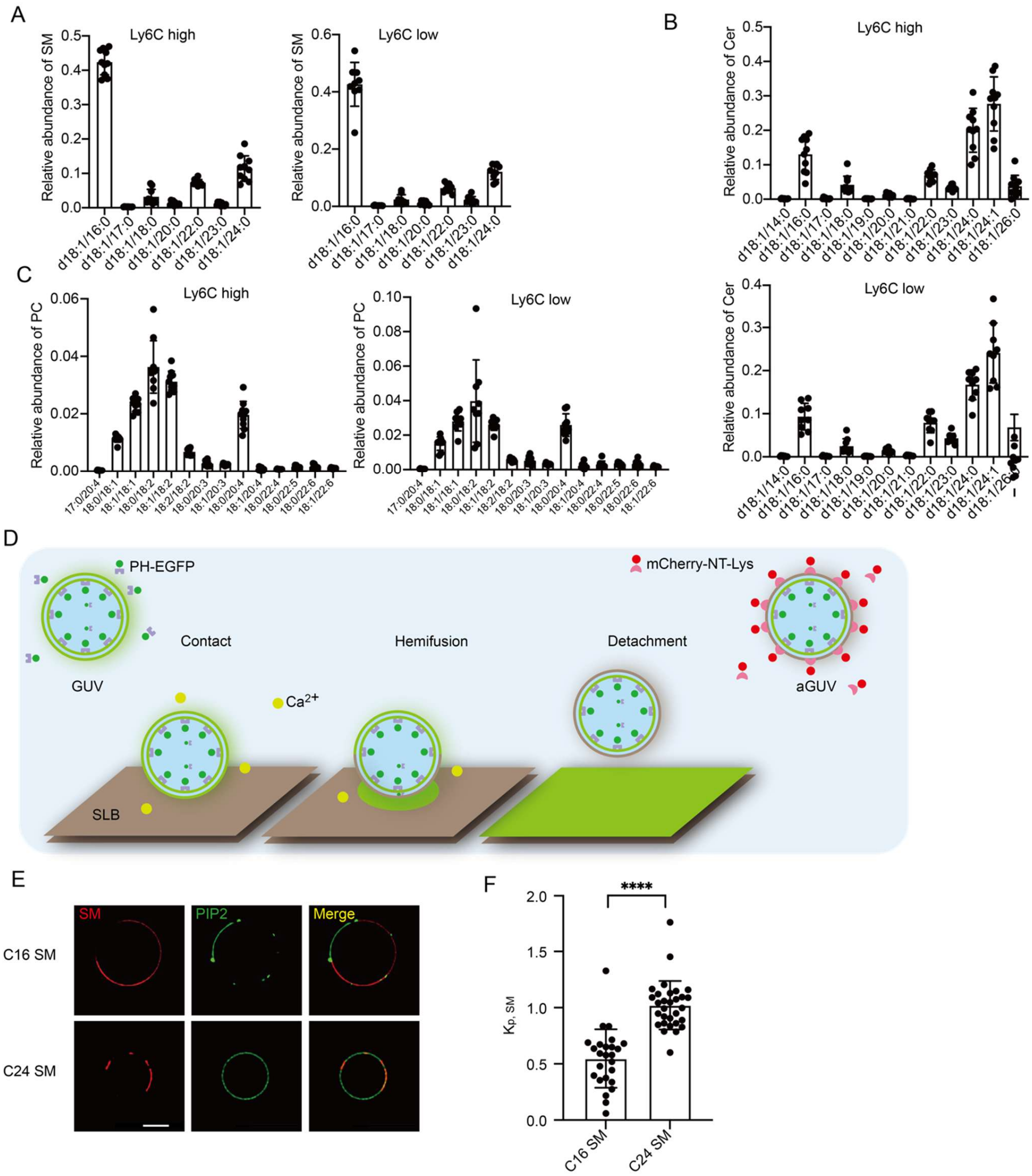
Very long acyl chain containing SM couples with PIP2 in vitro. A, B, C, Lipid extracts from mouse primary macrophages (Ly6C high and Ly6C low) were analyzed by LC-MS/MS. Relative abundance of different d18:1 SM (A), d18:1 Cer (B) and PC (C) species were calculated. The relative abundance of each acyl chain species was determined by summing the intensities of all species and normalizing to the intensity of specific acyl chain. n ≥ 8 samples. D, Schematic diagram of constructing asymmetric GUVs with PIP2 in the inner leaflet and SM in the outer leaflet. PIP2 contained GUVs contacted with SM contained SLBs, and addition of Ca^2+^ triggered the hemifusion between outer leaflet of GUVs and SLBs. E, Asymmetric GUVs with PIP2 in the inner leaflet and either C16 SM (upper) or C24 SM (lower) in the outer leaflet were settled down in imaging buffer. The distribution of PIP2 following SM phase separation was examined by confocal microscopy. Scale bars, 5 μm. F, The partition coefficient (Kp, raft) for asymmetric GUVs was calculated. Kp, raft was determined by the intensity of PH-EGFP in SM-enriched domains divided by the intensity in non-SM domains. n = 36 C16 SM and n = 34 C24 SM aGUVs from 3 independent experiments. Statistical comparisons: \*\*\**p* < 0.001, \**p* < 0.05, ns *p* > 0.05 (*t*-test).

As direct fluoresceine labels at the acyl chains impact lipid dynamics in the membrane^35^, we designed two protein probes to label head groups of PIP2 (PH-EGFP) and SM (Non-toxic lysenin variant, mCherry-NT-Lys) respectively (Figure S2E). Corresponding plasmids were expressed in BL21 *E. coli*, and the resulting probes were purified (see methods) via a His tag. Giant unilamellar vesicles (GUVs) containing SM or PIP2 were produced, and the lipid specificities were confirmed (Figure S2F, S2G). This orthogonal detection system allows us to simultaneously track SM-PIP2 interactions with spatiotemporal precision.

To investigate the interaction between SM and PIP2, we constructed protein-free symmetric GUVs with determined lipid composition to avoid the interference of downstream signaling and membrane proteins. The GUVs containing either C16 or C24 SM co-incorporated with PIP2, monitored through confocal imaging of PH-EGFP and mCherry-NT-Lys (Figure S3A). Both SM isoforms spatially segregated into microdomains that excluded PIP2 (Figure S3B-C). This finding rules out any interaction when both lipids were present in a single leaflet. One of the key features of eukaryotic membrane is the asymmetry^36^, characterized by the pure confinement of SM on the outer leaflet, and PIP2 the inner ^34,37^. We used several protocols to generate asymmetric GUVs (aGUVs), and eventually adopted a hemifusion-based procedure^38^ (Figure 2D, detailed in methods). Briefly, a solid supported lipid bilayer (SLB) containing SM were laid on a glass surface, and GUVs containing PIP2 produced otherwise were driven to roll on the SLB in the presence of Ca^2+^, resulting in the exchange of external leaflet by the lipids from the SLB (Figure S3D). Intriguingly, while C16 SM maintained its anti-registration with PIP2 domains, C24 SM did not exclude PIP2 (Figure 2E-F), indicating the interleaflet coupling between C24 SM and PIP2. Interestingly, outer leaflet C24 SM and C16 SM excluded inner leaflet PE in symmetric and asymmetric GUVs (Figure S3E-F), suggesting the specificity and importance of SM-PIP2 interleaflet coupling.

### Transbilayer coupling of SM and PIP2

To unveil the molecular basis of the coupling between SM and PIP2, we constructed two asymmetric membrane models for MD simulations. These models were designed to mimic aGUVs prepared in our experiments, with the outer leaflet composed of 1,2-dilinoleoyl-sn-glycero-3-phosphocholine (DIPC), C16 or C24 SM, and cholesterol. The inner leaflet contained DIPC and cholesterol, with a small amount of PIP2 (Figure S4A). After the bead was introduced above the membrane, the membrane gradually underwent endocytosis-like wrapping and formed a localized invagination. Concurrently, the lipids exhibited distinct phase separation, with SM and cholesterol clustering into liquid-ordered (Lo) domains, while DIPC mainly formed liquid-disordered (Ld) domains. As the invagination deepened, the Lo domains gradually migrated toward the wrapping region and ultimately formed a ring-like lipid raft accumulation around the bead (Figure 3A). This phenomenon was consistent with our experimental observations that beads approaching the membrane surface induced SM accumulation, suggesting that local membrane curvature might be a key factor driving lipid rearrangement. Notably, analysis of the radial enrichment profiles (see Figure S4C for details) showed that C24 SM was enriched to a greater extent than C16 SM (Figure 3A, Figure S4C). This could be attributed to the longer acyl chains of C24 SM, which can extend deeper into the membrane interior, thereby enhancing the coupling between the outer-leaflet Lo domains and inner-leaflet lipids. This inter-leaflet coupling might have facilitated the cooperative rearrangement of lipids in the inner and outer leaflets during membrane bending.

**Figure 3.**
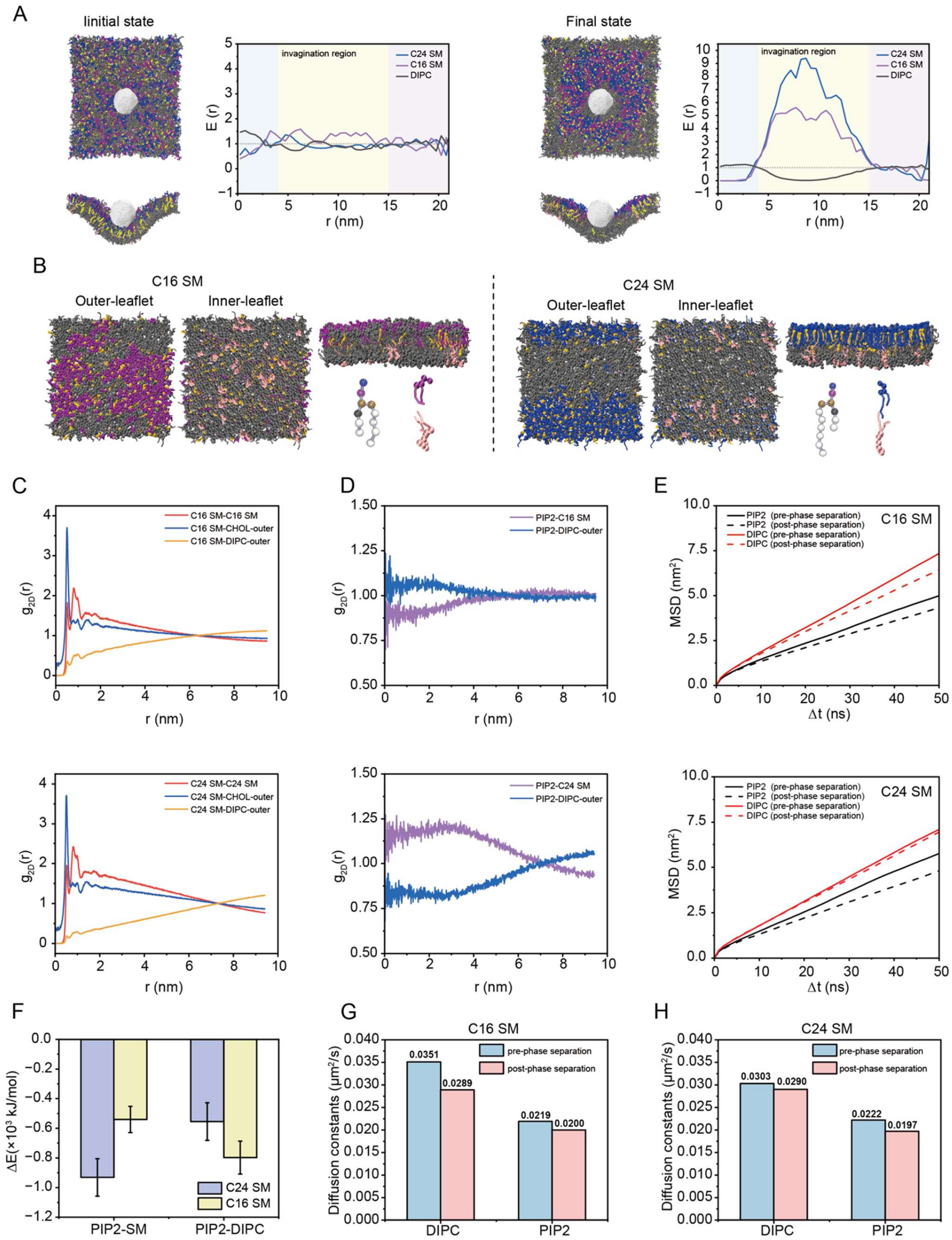
C24 SM couples with PIP2 in molecular dynamic simulation. A, Simulated snapshots showing ring-like lipid raft enrichment around the bead-induced membrane invagination. Radial enrichment profiles are used to quantify the spatial distribution and enrichment of different lipid components across distinct regions, where E(r)>1 indicates enrichment of the corresponding component in that region. Membrane components of C16 SM, C24 SM, DIPC, cholesterol, and PIP2 are displayed in purple, blue, gray, yellow, and pink, respectively. B, Simulated snapshots showing equilibrium structures of two membranes with intra-leaflet phase separation and inter-leaflet coupling. Each snapshot is displayed from top (upper left), bottom (upper right), and side views (lower left). Two SM and PIP2 molecules in direct contact are provided to illustrate the interdigitation effect modulated by the acyl chain length of SM (lower right). C, 2D radial distribution functions (RDF) of components in the outer leaflet to describe the phase separation of the outer leaflet in C16 SM (upper) and C24 SM (lower) systems. The grid width is 0.01 nm, with 941 values for the C16 SM system and 948 values for the C24 SM system. D, 2D RDF of inner leaflet located PIP2 with SM and DIPC in the outer leaflet to describe the distinct manner of inter-leaflet coupling between SM and PIP2. The grid width is 0.01 nm, with 941 values for the C16 SM system and 948 values for the C24 SM system. E, Mean squared displacement (MSD) of PIP2 (black) and DIPC (red) molecules in the inner leaflet before (solid line) and after (dashed line) intra-leaflet phase separation accompanied with inter-leaflet coupling. Output once every 1 ns, with 50 values per group. F, Comparison of the interaction energy generated by PIP2 with SM and DIPC molecules in the outer leaflet for C16 SM and C24 SM systems. Output once every 1 ns, averaging 500 values per group. G. Diffusivity of PIP2 and DIPC molecules in the C16 SM system before (blue) and after (pink) intra-leaflet phase separation accompanied with inter-leaflet coupling. Obtained from the curve fitting in Figure 3E. H. Diffusivity of PIP2 and DIPC molecules in the C24 SM system before (blue) and after (pink) intra-leaflet phase separation accompanied with inter-leaflet coupling. Obtained from the curve fitting in Figure 3E.

The bead was then removed to further investigate the phase behavior of the asymmetric membrane system itself. After 10 μs of simulation, the membranes reached equilibrium, with the outer leaflet exhibiting stable phase separation (Figure 3B, Figure S4B). The two-dimensional (2D) radial distribution functions (RDF) confirmed this phase separation phenomenon (Figure 3C). Clearly, PIP2 in the inner leaflet exhibited a marked localization preference underneath the Lo phase domain formed by C24 SM (Figure 3B). In contrast, most PIP2 molecules were randomly distributed in C16 SM system. To quantify the distinct nature of inter-leaflet coupling, we calculated the 2D RDF between PIP2 and DIPC/SM in the outer leaflet. Consistent with the visual observations, PIP2 formed more favorable contacts with C24 SM than with DIPC in the outer leaflet, while more DIPC molecules than C16 SM formed contacts with PIP2 (Figure 3D). These findings aligned with experimental observations, demonstrating that the inter-leaflet coupling is dictated by the acyl chain length of SM.

We presented a scaling analysis on the processes of phase separation and inter-leaflet coupling. Thermodynamically, the system free energy change can be decomposed into enthalpic and entropic contributions. Time evolutions of the interaction energy between different components within the outer leaflet revealed that the intra-leaflet phase separation is an enthalpy-driven process, as it was accompanied by decreases in SM-SM and DIPC-DIPC interaction energies albeit increase in SM-DIPC interaction energy (Figure S4D). The reduced lipid diffusivity post phase separation means an entropy decrease (Figure 3E), which is unfavorable to membrane phase separation. In accordance with this analysis, the membrane with C24 SM in the outer leaflet was more prone to phase separation due to a greater reduction in intermolecular interaction energy post separation (Figure S4D).

Similar to intra-leaflet phase separation, inter-leaflet coupling between SM and PIP2 is also sensitive to the acyl chain length of SM and can be understood from thermodynamics. Comparison of interaction energies of PIP2 with SM (C16/C24) and DIPC in the outer leaflet revealed that C24 SM showed favorable interactions with PIP2 (Figure 3F, S4E). Structural analysis suggested that the long acyl chains of C24 SM inserted deeply into the inner leaflet (Figure 3A, Figure S4F-I), establishing favorable contacts with the acyl chains of PIP2. This interdigitation effect was absent in C16 SM system due to the short acyl chains. We approached this issue using the mean square displacement (MSD) analysis before and after phase separation. Comparing the MSD curves and the fitted diffusion coefficients, the lipid diffusivity underneath the Lo phase domain was reduced by phase separation, which can be attributed to the interdigitation effect. Unlike the C16 SM system, where both PIP2 and DIPC exhibited lower diffusivity after phase separation (Figure 3G), the membrane with C24 SM showed a further reduction only in PIP2 diffusivity (Figure 3H), solidifying the role of C24 SM in regulating PIP2. These recruited PIP2 repelled DIPC molecules, making their diffusion less suppressed by phase separation. In contrast, fewer PIP2 were recruited beneath the Lo phase domain formed by C16 SM, with little repulsion of DIPC with a greater suppression of their diffusivity. Clearly, the suppression of lipid diffusion by inter-leaflet coupling corresponds to a decrease in system entropy, which is thermodynamically unfavorable (Figure 3H). These results revealed that the inter-leaflet coupling is an enthalpy-driven process modulated by the acyl chain length of SM.

To test whether interleaflet coupling persist when SMs of different chain lengths coexist, we constructed a membrane system containing both C16 SM and C24 SM in the outer leaflet and conducted MD simulations under the same conditions. The mixed membrane also exhibited clear Lo/Ld phase separation, with SM (C16 or C24) and cholesterol forming Lo domains and DIPC forming Ld domains (Figure S5A-B). Notably, the two SMs in the Lo phase were homogeneously mixed (Figure S5C). Comparison of RDF curves suggested that the introduction of C24 SM significantly promoted the enrichment of PIP2 beneath the Lo phase compared to the single C16 SM system (Figure S5D). Consistent with previous results, PIP2 exhibited a preference for C24 SM and formed stronger interactions with C24 SM (Figure S5E). We next examined whether this coupling depends on the type of unsaturated phospholipid. In the initial simulations, we used the model unsaturated phospholipid DIPC to promote clearer Lo/Ld phase separation, thereby facilitating the analysis of raft-like membrane organization. Replacing DIPC with less unsaturated DOPC yielded consistent results (Figure S5F-G). To further assess the generality of this coupling in a more biologically relevant lipid environment, we constructed an asymmetric plasma membrane model containing 48 distinct lipid species^39^. In agreement with our previous results, PIP2 selectively interacted with long-chain SM in this system (Figure S5H-K). Together, these results reinforce our conclusion that interleaflet coupling between SM and PIP2 is acyl chain length-dependent, with a preference for long-chain SM, and highlight its generality across diverse membrane systems.

### C24 SM governs PIP2 distribution in the cell membrane

MD analysis showed that SM-PIP2 mediated the cross-membrane coupling, live cell imaging suggested their relative co-localization at the contact site, and DiD showed no response to bead contact, confirming that this lipid reorganization was specific and not merely a byproduct of membrane wrapping (Figure S6A, S6B). Critically, the accumulations of SM-PIP2 and cortical cytoskeleton were highly synchronized (Figure 4A, 4B).

**Figure 4.**
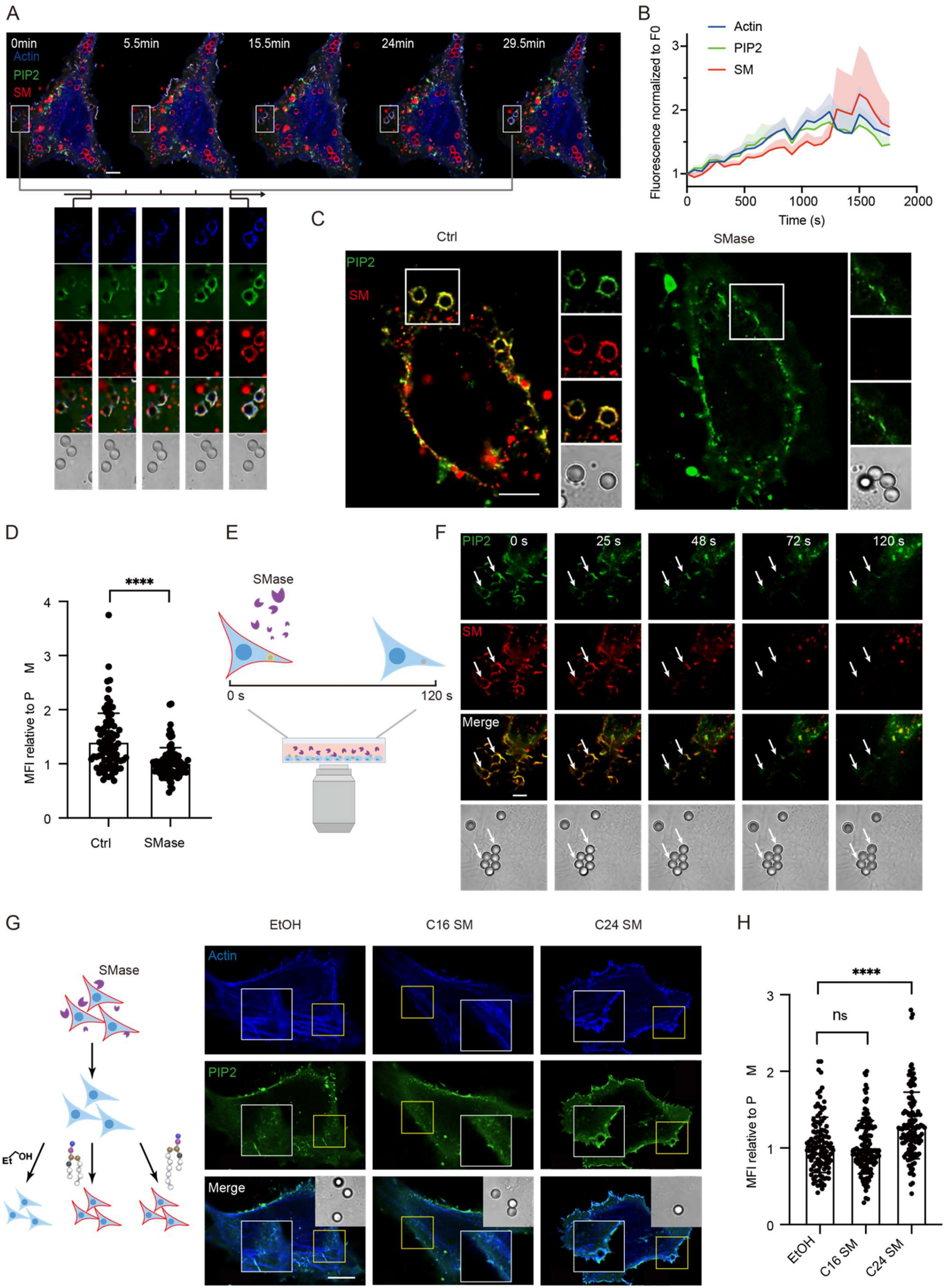
C24 SM is required for PIP2 accumulation. A, HeLa cells expressing PH-EGFP (PIP2) and Lifeact-BFP (actin) were stained with 50 μg mL^-1^ mCherry-NT-Lys, and incubated with 3 μm polystyrene beads. Time-lapse images were captured via confocal microscopy. Magnified regions of interest are provided at the bottom. Scale bars, 5 μm. B, Normalized mean fluorescence intensity of SM, PIP2 and actin during bead contact in HeLa cells. Data were presented as mean ± SEM. (lighter shading). n = 10 beads. C, HeLa cells expressing PH-EGFP were stained with 50 μg mL^-1^ mCherry-NT-Lys to visualize PIP2 and SM, respectively. Cells were treated with 0.5 IU mL^-1^ SMase or PBS control for 30 min and were incubated with 3 μm polystyrene beads for 20 min. The distribution of PIP2 and SM was assessed via confocal microscopy. Scale bars, 5 μm. Magnified regions of interest are shown at the right. D, Mean fluorescence intensity (MFI) of NT-Lys-mCherry at bead-cell contact sites relative to the plasma membrane (PM) was measured. n = 85 and n = 87 beads for control and SMase-treated groups, respectively. E, Schematic diagram for *in situ* SMase treatment. Cells were incubated with 3 μm polystyrene beads, and SMase was added into cells after PIP2 accumulation. F, HeLa cells expressing PH-EGFP were stained with 50 μg mL^-1^ mCherry-NT-Lys and incubated with 3 μm polystyrene beads. SMase (0.5 IU mL^-1^) was added *in situ*, and the distribution of SM and PIP2 was monitored by time-lapse imaging as shown in (E). Scale bars, 5 μm. G, HeLa cells expressing PH-EGFP were treated with SMase (0.5 IU mL^-1^) for 30 min and then reloaded with 10 μg mL^-1^ C16 SM or C24 SM. Cells were incubated with 3 μm polystyrene beads for 20 min, and the distribution of PIP2 was observed by confocal microscopy. Amplified regions show bead contact areas. Scale bars, 10 μm. H, MFI of PH-EGFP at bead-cell contact sites relative to the PM was measured. n = 114, 131, and 121 beads for EtOH, C16 SM, and C24 SM groups, respectively. Statistical comparisons: \*\*\**p* < 0.001, \**p* < 0.05, ns *p* > 0.05 (*t*-test).

To explore whether PIP2 recruitment relies on the SM in the outer leaflet, rather than a mechanistically unrelated parallel event, we treated cells with purified recombinant sphingomyelinase (SMase) from *Bacillus cereus*, which hydrolyzes SM into ceramide and phosphocholine (Figure S6C). In these cells, PIP2 failed to accumulate at bead-contact regions (Figure 4C, 4D). We also treated the cells with SMase after PIP2 has been extensively accumulated at bead-contact site. In a period of 120 seconds, SM disappeared with the addition of SMase, which was echoed by similar dissipation of PIP2 (Figure 4E, 4F). These findings showed that SM is essential for not only recruiting PIP2 but the maintenance of its clustering.

To ascertain that the long acyl chain of SM is critical for the coupling, we treated the cells with SMase to deplete SM, and replenished the membrane with either C16 or C24 SM (Figure S6E). PIP2 accumulated at bead-contact sites only in C24 SM-reconstituted cells, while it remained dispersed in C16 SM-treated cells (Figure 4G, 4H). C18 SM shows abundance in brain tissue^40^, implying a critical role in signaling of specific cells. To explore the ability of C18 SM in inter-leaflet coupling, we replenished SMase-treated cells with C18 SM, and found that this led to the recovery of PIP2 enrichment at bead-contact regions (Figure S6D), implying that C18 SM also can interact with PIP2. Accordingly, C18 SM did not exclude PIP2 in asymmetric GUVs while showed anti-registration with PIP2 in symmetric GUVs (Figure S6E). The coupling between C18 SM and PIP2 was also observed in MD simulations (Figure S6F), with longer distance formed between the terminal acyl chain groups of C16 SM and PIP2 compared to those of C18 and C24 SM (Figure S6G).

In the de novo synthesis pathway of SM, the acyl chain length of SM is determined at the step of ceramide, and controlled by different isoforms of Ceramide synthases (CERS). We examined the expression of CERS isoforms in HeLa cells and found that CERS2 and CERS5 were the primary isoforms (Figure S6G). CERS2 and CERS5 predominantly produce very-long-chain (C24) and short-chain (C16) ceramides, respectively^45^. To verify the role of C24 SM in PIP2 responding to beads, we genetically downregulated CERS2 by siRNA, and found abolished PIP2 enrichment upon beads contact, while C24 SM addition recovered the accumulation of PIP2 in the beads-contact sites (Figure S6H-I). These results suggested that the length of SM acyl chains is critical for efficient PIP2 membrane organization.

### C24 SM-PIP2 axis contributes to phagocytosis

Ligation of SM has been reported to trigger signal transduction^28,41^ and long acyl chain containing SM has participated in phagocytosis^42^. As we have established the direct coupling of SM-PIP2 in a model membrane with defined lipids, we attempted to reveal how this event leads to phagocytosis. SMase was used to deplete SM and the removal was assayed with mCherry-NT-Lys fluorescence staining (Figures S7A). SMase-treated cells showed a significant reduction in receptor-independent phagocytosis compared to control cells (Figure 5A). To correlate the phagocytosis efficacy to the length of SM acyl chain, we reconstituted SM-depleted cells with either C16 or C24 SM. Fluorescence quantification confirmed that both SMs were equally incorporated into the membrane (Figure S7B). C24 SM supplementation restored phagocytic activity (Figure 5B), while C16 SM failed, even at higher concentrations (Figure S7C).

**Figure 5.**
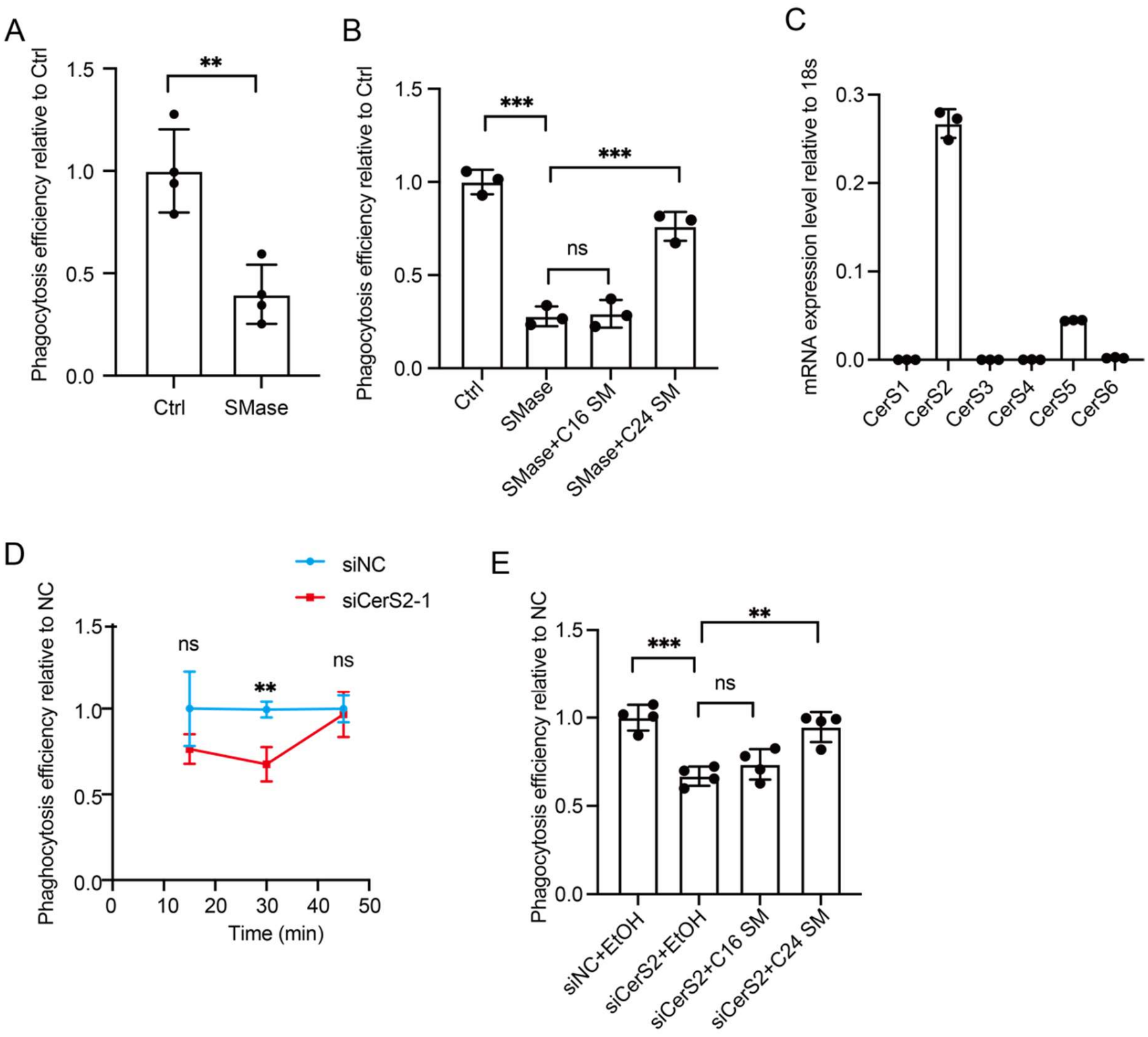
C24 SM is required for phagocytosis. A, Raw264.7 cells were treated with 0.5 IU mL^-1^ for 30 min and then incubated with 3 μm polystyrene beads for 30 min. Phagocytosis efficiency was measured and normalized to the control. n = 4 replicate wells. B, Raw264 cells were treated with 0.5 IU mL^-1^ SMase for 30 min, and then incubated with 3 μm polystyrene beads for 30 min in the presence of 1 μg mL^-1^ C16 SM or C24 SM. Phagocytosis efficiency was examined and normalized to the control. n = 3 replicate wells. C, The CerS expression levels of Raw264.7 cells were assessed by RT-qPCR and normalized to 18s rRNA. n = 3 replicate wells. D, Raw264.7 cells were transfected with *CerS2* targeted siRNA or negative control (siNC) for 48 h, and incubated with 3 μm polystyrene beads for the indicated times. Phagocytosis efficiency was examined and normalized to NC. n = 4 replicate wells. E, Raw264.7 cells were transfected with *CerS2* targeted siRNA for 48 h, and 1 μg mL^-1^ C16 SM or C24 SM were loaded onto cells for 1 h. Cells were incubated with 3 μm polystyrene beads for 30 min, and phagocytosis efficiency was examined and normalized to control. EtOH treatment as the control for SMs. n = 4 replicate wells. Statistical comparisons: \*\*\**p* < 0.001, \**p* < 0.05, ns *p* > 0.05 (*t*-test).

To confirm the role of long acyl chain SM from a different angle, we blocked the SM availability at its synthesis. Sphingomyelin is synthesized from ceramide and phosphatidylcholine by Sphingomyelin synthases (SMS) located at the plasma membrane (SMS2) and the Golgi (SMS1). To reduce the amount of SM in the plasma membrane, SMS2 was blocked with shRNA while SMS1 was inhibited with SMS1-In-1^43^. This combination reduced the phagocytosis efficiency and the reduction was rescued only by C24 SM reloading (Figure S7D-F).

Similar to HeLa cells, we found *CerS2* and *CerS5* were also the primary isoforms in Raw264.7 cells (Figure 5C). This finding provides credence to the two cohorts of acyl chain lengths of SM finally reaching the plasma membrane. To assess the functional impact of very-long-chain SM in phagocytosis, we performed *CerS2* knockdown experiments. These cells showed reduced *CerS2* expression levels (Figures S7G) and a significant decrease in phagocytic capacity (Figure 5D, S7H). Again, the defect was rescued by C24 SM, but not C16 SM (Figure 5E).

### Direct ligation of SM drives phagocytosis

To create a pseudo “receptor” phagocytosis for lipid-based signaling, we coated beads with purified synthesized NT-Lys to induce SM clustering, and used synthesized PLCδ1 PH domain as a control as the PIP2 is sequestered to the inner leaflet. The efficiency of proteins absorbed onto beads was comparable (Figure S8A). Time-course analysis showed that NT-Lys-coated beads exhibited significantly higher internalization rates than control beads (Figure 6A), correlating with elevated Syk phosphorylation (Figures 6B). Notably, this enhanced phagocytosis was also observed in DC2.4 cells and primary macrophages (Figure S8B, S8C). Crucially, CerS2 knockdown abolished the phagocytic advantage of NT-Lys coated beads (Figure 6C), confirming that very-long-chain (C24) SM is critical in this enhanced effect. Outer leaflet replacement of C24 SM further increased the phagocytosis of NT-Lys-coated beads over the PH (Figure S8D).

**Figure 6.**
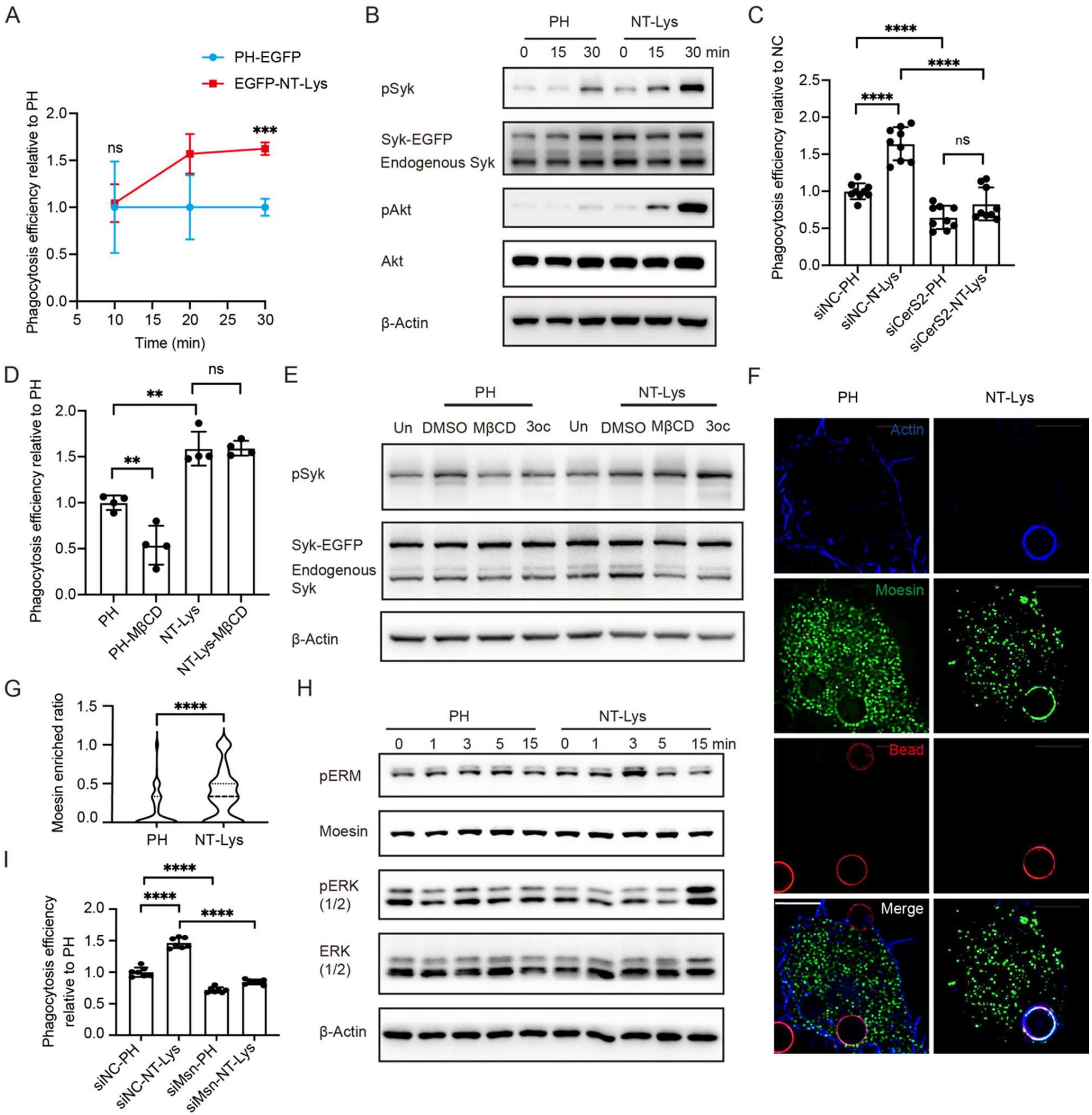
Clustering SM promote phagocytosis. A, Raw264.7 cells were incubated with PH-coated and NT-Lys coated 3 μm beads for indicated times. Phagocytosis efficiency was examined and normalized to PH coated beads. n = 4 replicate wells for 10-min incubation and n =3 replicate wells for other groups. B, Syk-EGFP expressing Raw264.7 cells incubated with PH- or NT-Lys coated 3 μm beads for the indicated time, and were subjected to western blot analysis. N= 3 independent experiments. C, Raw264.7 cells were transfected with siRNA for 48 h, and incubated with PH- or NT-Lys coated 3 μm beads for 30 min. The phagocytosis efficiency was examined and normalized to PH. n = 9 replicate wells from 3 independent experiments. D, Raw264.7 cells were incubated with PH and NT-Lys coated 3 μm beads for 30 min in the presence of 10 mM MβCD and, and phagocytosis efficiency was examined and normalized to PH coated beads. n = 4 replicate wells. E, Syk-EGFP expressing Raw264.7 cells were incubated with PH and NT-Lys coated 3 μm beads in the presence of 10 mM MβCD or 10 μM 3oc, and collected for western blot analysis. N = 3 independent experiments. F, Raw264.7 cells were incubated with 3 μm PH- or NT-Lys coated beads for 15 min and fixed. Moesin was visualized with antibodies and cytoskeleton was stained with actin probe, and SIM was used to obtain fluorescence images. Scale bars, 5 μm. G, Moesin enrichment ratio in F was calculated and determined by the number of Moesin-recruited beads divided by the total number of beads attached to the cells. n = 128 and n = 148 cells for PH and NT-Lys groups, respectively. H, Raw264.7 cells incubated with 3 μm PH or NT-Lys coated beads for the indicated time were subjected to western blot analysis. N = 3 independent experiments. I, Raw264.7 cells were transfected with siRNA targeting *Msn* for 48 h, and phagocytosis efficiency of PH or NT-Lys coated beads was measured and normalized to PH. n = 9 replicate wells from 3 independent experiments. Statistical comparisons: \*\*\**p* < 0.001, \**p* < 0.05, ns *p* > 0.05 (*t*-test).

One study suggested that crosslinking SM with NT-Lys can spontaneously activate the ITAM of human FcγR IIA^44^. To examine whether NT-Lys-coated microspheres enhance phagocytosis through Fc receptor activation, we treated cells with a Fc receptor blocker. FcR-mediated phagocytosis was reduced, and PH- and NT-Lys-coated beads were unaffected (Figure S8E). This suggests that NT-Lys-induced SM clustering enhances phagocytosis through a receptor-independent mechanism.

Classical lipid rafts are typically composed of SM-cholesterol complexes, and SM clustering drives the coalescence of rafts, concentrating raft-associated signaling proteins^44,45^. To directly test whether the coalescence by lipid rafts or SM ligation itself possesses signaling capacity, we used cholesterol-depleting agents (MβCD/3oc) during phagocytosis. Raft disruption selectively impaired internalization of PH domain-coated beads, while NT-Lys-coated beads maintained both phagocytic efficiency (Figure 6D, S8F) and Syk phosphorylation (Figure 6E, S8G). This functional decoupling indicates that SM clusters can autonomously initiate signal transduction, independent of the canonical raft architecture.

To verify the importance of SM-PIP2 coupling in phagocytosis, we block PIP2 by geneticin treatment and found the phagocytosis efficiency was dramatically decreased (Figure S8H). Consistently, the recruitment of Syk by NT-Lys coated beads was reduced by geneticin addition (Figure S8I). Furthermore, C24 SM supplement in SMase treated cells restored the Syk accumulation around NT-Lys coated beads, which was abolished by PIP2 blockage (Figure S8J). These results indicated that clustering C24 SM promoted phagocytosis through PIP2 and both as upstream molecules for Syk signaling.

As we previously reported, PIP2 initiates phagocytic signaling dependent on Moesin^14^. We next investigated the role of Moesin. Using super-resolution SIM imaging, we observed enhanced Moesin accumulation at phagocytic cups formed around NT-Lys-coated beads compared to PIP2-targeting PH coated controls (Figures 6F-G). Consistent with this, NT-Lys stimulation triggered significantly higher Moesin phosphorylation than PH coated beads (Figure 6H, S8K). After PIP2 blockage by geneticin, the enrichment of Moesin was decreased (Figure S8L), supporting that PIP2 transmit signal to Moesin. To establish a functional link between SM microdomains and PIP2 signaling, we generated *Msn*-deficient cells (Figures S8M, S8N). *Msn* knockdown specifically abolished the phagocytic and Syk recruitment advantage of NT-Lys-coated beads (Figure 6I, Figure S8O), demonstrating that SM clustering potentiates Syk mediated phagocytosis via a PIP2-dependent mechanism.

To explore whether the SM-PIP2 signaling axis, while primordial in time, still plays its part in modern FcR signaling, we used IgG-opsonized beads to engage Fcγ receptors (FcγR). SMase treatment significantly impaired FcγR-mediated phagocytosis but the defect was rescued by C24 SM repletion (Figure S9A, S9B), corroborating previous studies^46,47^. More specifically, knockdown of *CerS2* led to a marked reduction in early-phase phagocytosis (within 5 minutes) (Figure S9C). Supplementation with C24 SM partially rescued this defect (Figure S9D), indicating that C24 SM is crucial for the initiation of phagocytic cup formation. *Msn* knockdown led to reduced internalization of IgG-coated beads at 10 minutes (Figure S9E), mirroring the kinetics observed in CerS2-deficient cells. These observations position C24 SM-PIP2 functioning as a crucial lipid mediator during receptor-independent and receptor-dependent pathways.

### FcR-based phagocytosis has an efficacy increase in comparison to the lipid-based event

Phagocytosis is one of the defining and universal features of earlier unicellular eukaryotes. In complex metazoans, with the division of labor, phagocytosis becomes cell type-restricted. In vertebrates, it becomes a specialized function of myeloid cells, and commonly mediated by receptors^14^.

To elucidate the difference between Fc receptors and lipid-based phagocytosis, we compared particle internalization dynamics across three activation modes: unmodified (PH domain used as a label), NT-Lys-coated, and IgG-opsonized beads. We observed a temporal divergence in internalization efficiency. IgG-mediated phagocytosis showed a rapid increase in particle uptake (>10-fold higher efficiency within 10 minutes), whereas NT-Lys, progressively surpassed PH control over 30 minutes (Figure 7A). The phagocytic cup induced by different beads was analyzed, and the result showed IgG induced rapid cortical actin rearrangement within 3 minutes, whereas the lipid-induced cytoskeletal changes were more gradual (Figure 7B). Particle size significantly influenced phagocytic efficiency. While 3 µm beads showed comparable uptake across all activation modes (IgG 2 folds higher than PH), IgG-mediated uptake of 6 µm was 5 folders higher (Figure 7C).

**Figure 7.**
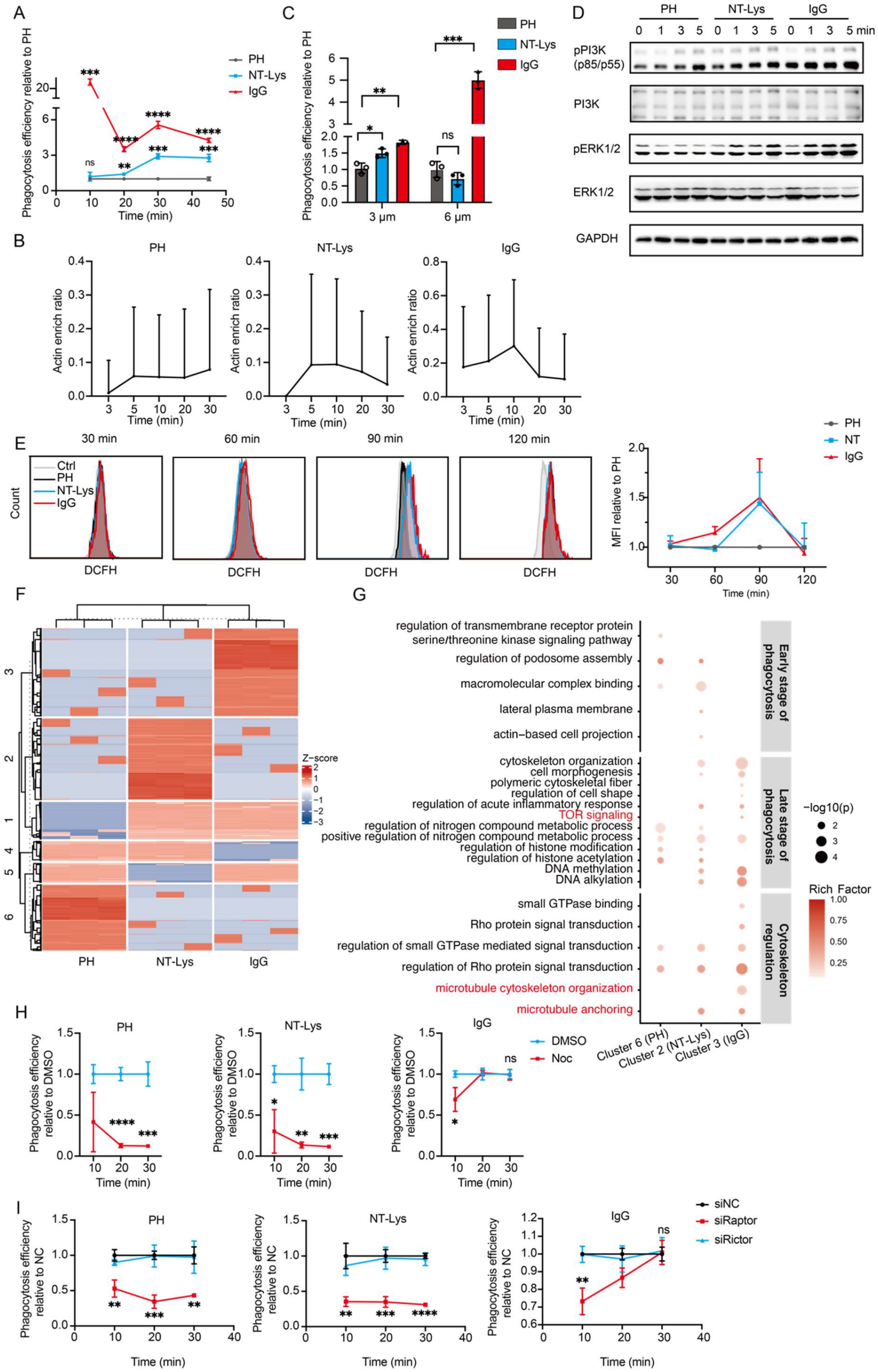
Lipid-mediated less efficient and robust phagocytic signaling. A, Raw264.7 cells were incubated with PH, NT-Lys, and IgG coated 3 μm beads over the indicated time, and phagocytosis efficiency was measured and normalized to PH coated beads. n = 3 replicate wells. B, Raw264.7 cells incubated with 3 μm PH, NT-Lys, or IgG coated beads for the corresponding times were fixed and stained with cytoskeletal probes. The formation of phagocytic cups was counted. The actin enrichment ratio was determined as the number of phagocytic cups divided by the total number of beads contacted by the cells. n > 100 cells. C, Raw264.7 cells were incubated with PH, NT-Lys, and IgG coated 3 μm or 6 μm beads for 30 min. Phagocytosis efficiency was measured and normalized to PH coated beads. n = 3 replicate wells. D, Syk-EGFP expressing Raw264.7 cells incubated with PH, NT-Lys, or IgG coated 3 μm beads for the indicated time, and cells were subjected to western blot analysis. n = 3 independent experiments. E, Raw264.7 cells were loaded with ROS probes (DCFH) and incubated with PH, NT-Lys, or IgG coated 3 μm beads for indicated times. The fluorescence intensity of DCFH in cells was measured by flow cytometry. Data from the PH group were used for normalization. n = 3 replicate wells. F, Raw264.7 cells were incubated with PH, NT-Lys, and IgG coated 3 μm beads for 5 min, and subjected to phosphoproteomic analysis. Heatmap showing phosphoproteomic data. The degree of phosphorylation at specific sites is represented by the z-score. G, Phosphorylated sites from PH (Cluster 6), NT-Lys (Cluster 2), and IgG (Cluster 3) coated beads treatments were subjected to GO enrichment analysis. H, Raw264.7 cells were pretreated with 1 μM nocodazole (Noc) for 30 min and incubated with PH, NT-Lys, or IgG coated 3 μm beads for the indicated times. Phagocytosis efficiency was measured and normalized to PH. n = 3 replicate wells. I, Raw264.7 cells transfected with siRNA for 48 h were incubated with PH, NT-Lys, or IgG coated beads for the indicated times, and phagocytosis efficiency was examined and normalized to negative control (NC). n = 3 replicate wells. Statistical comparisons: \*\*\**p* < 0.001, \**p* < 0.05, ns *p* > 0.05 (*t*-test).

We further compared the differences in two key activation events: PI3K and ERK. IgG induced rapid phosphorylation of both within 1 minute, with p55 PI3K phosphorylated immediately upon contact (Figure 7D). NT-Lys bead -induced phosphorylation was evident at 3 min. The phagocytic program orchestrates several other intracellular activation events. We mapped reactive oxygen species (ROS) dynamics. IgG triggered earlier ROS production, starting at 60 minutes, while NT-Lys was 30 min behind. This effect was nearly absent with PH (Figure 7E).

To compare three modes of phagocytosis systematically, we performed large-scale phosphoproteomics profiling (Figure S10A). We identified 19,601 phosphorylation sites across 38,627 phosphopeptides, revealing distinct stimulus-specific signatures. Principal component analysis (PCA) of phosphorylation landscapes unveiled a signaling continuum (Figure S10B), FcγR activation dominated PC1 (20.8% variance), PH aligned with PC2 (17.8% variance) and NT-Lys occupied an intermediate space. Hierarchical clustering of phosphorylated sites was performed, and revealed six distinct signaling modules. Specific clusters were enriched in response to PH (Cluster 6), NT-Lys (Cluster 2), and IgG (Cluster 3) stimulation (Figure 7F). Importantly, kinase-substrate enrichment analysis (KSEA) showed that IgG and NT-Lys activated overlapping kinases, indicating that these two engage similar downstream pathways (Figure S10C). We integrated our phosphoproteomics data into PI3K and MAPK-ERK pathway mappings from the KEGG database. The results showed that IgG-mediated signaling was clustered at the downstream, and NT-Lys in comparison remained upstream, indicating a delay in reaching these two pivotal phosphorylation states (Figures S10D-E), explaining delayed activation of NT-Lys through progressive signal amplification. To gain insight into the biological relevance of phosphoproteome identified, gene ontology (GO) enrichment analysis was performed. Phosphorylated sites from PH/NT-Lys were enriched in early phagocytic programs – transmembrane signaling initiation, pseudopod assembly via cytoskeletal remodeling, and membrane fluidity modulation. In contrast, sites from NT-Lys/IgG devoted to late-stage processes – target-adaptive cell deformation and inflammatory response potentiation (Figure 7G).

In the GO enrichment analysis, two groups of events not commonly associated with phagocytosis were present: microtubules and TOR signaling^48,49^. The involvement of microtubules in FcR-mediated phagocytosis has been elusive, with some suggesting their inhibitory role in the process^50,51^. We treated cells with Nocodazole, a microtubule inhibitor. Inhibition of microtubule assembly dramatically reduced phagocytosis efficiency for PH- and NT-Lys-coated beads, but only minimally affected IgG-mediated uptake in the early phases (Figure 7H). Our results are in line with the observations that microtubules are uniquely important in non-FcR-mediated particle uptake^52^. To investigate the involvement of mTOR in phagocytosis, pharmacological inhibitor Torin1 (inhibiting both mTORC1/2) was used and showed distinct phenotypes: IgG-mediated phagocytosis was less impaired, while lipid-mediated engulfment was progressively blocked over time (Figure S10F). While mTORC2 is not involved in any form of phagocytosis, mTORC1 ablation impaired lipid-driven phagocytosis during a prolonged engulfment (30 minutes) (Figures 7I, S10G-I). These unexpected involvements seemed to suggest that FcR-mediated phagocytosis, while capable of activating mTOR and microtubules, can rely on the main phagocytic signaling pathways for robust uptake. The lipid-based phagocytosis, in a prolonged process, may call for help in cytoskeletal remodeling and metabolic assistance.

## Discussion

ITAM phosphorylation is the common conduit of T cell, B cell and Fc receptor activation. All these three receptors form large membrane signaling complexes that coordinate and propagate the activation signal across the plasma membrane. In nearly all these complexes, the target-recognition (specificity determinant) transmembrane proteins are attached to the ITAM-containing construct in the membrane via protein-protein link (such as the case of TCRαβ chains and ζ chain). This setup then reaches the membrane proximal kinases of Syk (or Zap70), which serves as the pivot for downstream signaling. However, our understanding of the primordial form of ITAM phosphorylation via membrane lipid binding remains opaque.

In an asymmetrical bilayer, cross membrane coupling (domain registration)^15^ can occur in the resting state, such as in the caveoli^46,53^. Particle binding can efficiently sort the membrane lipids and lead to formation of Lo domains, and those Lo once stabilized can attract PIP2 on the inner leaflet^14^. Cross leaflet coupling has been observed for several other lipid species. Using fluorescence correlation spectroscopy (FCS), Mandal et al. found that the diffusion coefficient of fluorescent lipids in long acyl-chain SLBs decreased, indicating inter-leaf interactions in the bilayer^54^. Shimizu et al. added poly-lysine to aggregate anionic lipids on the outer leaflet of GUVs, reducing the diffusion coefficients of lipids on both leaflets^55^. Outer-leaflet SM can induce the phase separation of PC in the inner leaf to form Lo phase^18^. In addition to PC, Rog et al. revealed that C24 SM couple with PS in the presence of cholesterol through atomic molecular dynamic simulation^17^.

SM species are peculiar in their unusual segregations of their single acyl chain lengths, in a sharp contrast to other phosphoryl lipids with dual acyl chains. Most tissues and cells are dominated by C16 and C24 acyl chains SM, especially immune cells, while C18 SM is also abundant in neurons^40^. Notably, C18 SM could also interact with PIP2 (Figure S6D-F), potentially indicating that it is responsible for signal transduction in neurons. This distinction of the ability to interact with PIP2 is seemingly determined by their acyl length. The impact of two carbon difference between C16 and C18 appears to be remarkable. We found that the distance between the terminal coarse-grained beads of C18 SM and PIP2 was nearly 0 nm, while the same displacement for C16 was quite larger (Figure 6G). These results seem to suggest that with regard to the bilayer coupling, C18 is the cutoff number of carbons needed. In the immune system, the sphingosine chain length of SM is fixed (d18:1), several enzyme groups are dedicated to produce the acyl chain of different lengths^56^. Yet, the enzymes that mediate the production of medium lengths appear to be suppressed, leaving the final products falling into two different categories of contrasting lengths with C16 and C24^31^ in immune cells. Whether this segregation was an evolutionary precursor of contact-mediated phagocytosis remains to be determined.

Using synthetic asymmetric GUVs and recombinant SM and PIP2 labels produced in our lab, we demonstrated in this report that SM with a long acyl chain couples with PIP2 across the membrane, while PE could not be attracted by any SMs (Figure S3E-F). Our system does not use fluorescently labeled lipids at the acyl chain, and should be considered minimally disruptive to the membrane dynamics. Indeed, atomistic simulations confirmed the finding. The underlying events can be summarized as follows: In the outer leaflet, SM molecules colocalize among themselves, as do DIPC. A higher energy barrier is present between these two cohorts, delineating the tendency of ordered domain formation with SM. This phenomenon is also seen with DIPC and PIP2 on the inner leaflet. Critically, C18 or C24 SM and PIP2 interaction energy across the membrane with their acyl tails is markedly lower than that between other couplings, suggesting a stronger colocalization preference of PIP2 for long acyl chain contained SM. Our calculation indicates that this coupling is predominantly enthalpy-driven through stable molecular interactions. We further confirm the participation of SM using either in situ lipid replacement or biochemical or genetic blockage of SM synthesis. The results also suggest that SM with long acyl chain transmits extracellular phagocytic signals to PIP2 in the inner leaflet, triggering phagocytosis.

While the specificity determinants of receptor-mediated phagocytosis likely emerged after the Cambrian explosion ∼0.5 Ga ago (the emergence of complex life forms), all the required apparatus for lipid-based phagocytosis were present in unicellular eukaryotes^14^. Regarding the membrane, modern phospholipids with ethanolamine, choline, serine, and inositol heads existed in both bacteria and eukaryotic organisms^57–59^, and sphingolipids are mostly found in eukaryotes ^59,60^. This temporal precedence suggested that lipid-based phagocytosis might be the older and primitive form of uptake. Phosphoproteomics analysis reveals that lipid-mediated phagocytic signaling closely mirrors receptor-driven signaling. This suggests that lipid-based transmembrane signaling might be in some ways related to the more specialized receptor-mediated pathways. Yet, receptor-mediated phagocytosis occurs rapidly and with less reliance on other unrelated cellular functions, implying that receptors have evolved to maximize efficiency and robustness in immune responses. In comparison, lipid-mediated signaling relies on the slower process of SM aggregation, and on mTOR and microtubule for target uptake. While the two forms of phagocytosis can be viewed as parallel cellular functions in modern phagocytes, a direct order of evolutionary descendance requires significantly more evidence than provided in this work. In this work, we mainly focused on the signaling cascade to and from the Syk axis, yet the totality of phagocytosis requires cytoskeletal regulation, metabolic dynamics, organelle maturation as well as enzymatic processing. None of these aspects were probed in this work. Therefore, our findings can only be of value with the substantial collaborative evidence that is yet to emerge.

## Acknowledgments

This work was supported by the National Key R&D Program of China (2023YFC2306300), the National Natural Science Foundation of China (32371459), the Natural Science Foundation of Shandong Province (ZR2021YQ23), and the Taishan Scholars Program of Shandong Province (tsqn202507103). The work was also supported by the Center for Life Sciences, the Institute for Immunology, and the School of Basic Medical Sciences at Tsinghua University. We would like to acknowledge the assistance of the SLSTU-Nikon Biological Imaging Center, the Cell Biology Facility, and the Imaging Core Facility at Tsinghua University for excellent support with imaging and analysis. We thank Drs. Erwin London and Guangtao Li of Stony Brook University (New York) for help with membrane outer leaflet lipid exchange; Yanli Zhang for assistance with the FV1200 confocal microscope; Bin Liang for assistance with SIM; Jinyu Wang for assistance with the Nikon A1RSiHD25 laser scanning confocal microscope; and Weihua Wang for performing lipidomics.

## Author Contributions

CZ designed and performed all the cell and membrane work and analyzed the data. JC (Jie Chen) performed molecular dynamics simulations under the guidance of YT. JC (Jiawei Chen) performed lipidomics and phosphoproteomics analyses. HR, CH, SL and YX helped with cell culture and cell experiments. WW provided support in dynamics simulations. JL produced primary macrophages. CZ and YS wrote the manuscript. YS was responsible for the conceptual development.

## Materials and Methods

### Cell culture and drug treatment

Raw264.7 and HeLa cells were cultured at 37 °C and 5% CO_2_ in Dulbecco’s modified Eagle’s medium (DMEM) with 10% fetal bovine serum (FBS), DC2.4 cells were cultured in RPMI-1640 medium containing 10% FBS. Primary bone marrow derived macrophages were induced by 25 ng mL^-1^ M-CSF from bone marrow cells^61^, were cultured in RPMI-1640 medium containing 10% FBS. For SMase treatment, 0.5 IU mL^-1^ SMase were added to cells for 30 min at 37 °C.

### Reagents

Anti-Moesin (ab151542) (1:1000), anti-phospho-ERM (ab76247) (1:1000) and anti-GM1 (ab23943) (1:100) were purchased from Abcam. Anti-Syk (2712) (1:1000), anti-phospho-Syk (2710) (1:1000), anti-phospho-Erk1/2 (9101) (1:1000), anti-Erk1/2 (9102) (1:1000), anti-phospho-Akt (9271) (1:1000), anti-Akt (9272) (1:1000), anti-Phospho-PI3 Kinase p85/p55 (4228) (1:1000), anti-phospho-p70 S6 Kinase (Thr389) (9205) (1:1000), anti-p70 S6 Kinase (9202) (1:1000) were purchased from CST. PI3 Kinase p85 (A22996) (1:1000) was purchased from Abconol. Anti-GAPDH (60004) (1:10000) and anti-β-Actin (66009) (1:10000) were purchased from proteintech. Anti-rabbit-IgG (BE0101) (1:10000) and anti-mouse-IgG (BE0102) (1:10000) were purchased from EASYBIO. 3oc (10007895) was purchased from Cayman. MβCD (C4555), *Bacillus cereus* SMase (S9396), and polyvinyl alcohol (PVA (814894)) were purchased from Sigma-Aldrich. CTxB- Alexa Fluor 555 (C34776), CTxB- Alexa Fluor 647 (C34778), CTxB- Alexa Fluor 555 (C34776), DiD (V22887) ActinGreen™ 488 Ready Probes™ (R37110), Goat anti-Rabbit IgG-DyLight™ 405 and CellMask Actin Tracking Stains (A57243) were purchased from Invitrogen. Torin1 (HY-13003), SMS1-In-1 (HY-135642) and Nystatin (HY-17409) were purchased from MCE. C16 SM (d18:1/16:0) (860584), C18 SM (d18:1/16:0) (860586), C24 SM (24:0 SM) (860592), DOPC (850375) and 18:1 NBD PE (810145) were purchased from Avanti Polar Lipids. Cholesterol (C104032) was purchased from Aladdin. Nocodazole (S2775) were purchased from Selleck. ROS detection kit (S0033S) was from Beyotime. MαCD was a gift from Erwin London (Department of Biochemistry and Cell Biology, Stony Brook University).

### Plasmids

pET28 His6–mCherry–NT-Lys was purchased from RIKEN BioResource Research Center, DNA BANK^62^. pET28 His6-EGFP–NT-Lys was constructed by replacing mCherry of pET28 His6–mCherry–NT-Lys with EGFP. PH-PLCδ-EGFP (Addgene #35142), PH-PLCδ-mCherry (Addgene #36075), and Lifeact-TdTomato (Addgene # 54528) vectors were purchased from Addgene, and Lifeact-BFP was constructed by replacing TdTomato with BFP. pET15b-PH-EGFP-His6 and pET15b-PH-mCherry-His6 were constructed by cloning PH-PLCδ-EGFP and PH-PLCδ-mCherry into pET15b vector.

### Lipid profiling by LC–MS/MS

1×10^7^ Raw264.7 cells were washed with cold PBS for three times, and collected by scraping. Total lipids were extracted from two independent preparations. Four volumes of dichloromethane: methanol (2: 1, vol/vol) were added to cell pellets, and vortexed for 5 min to mix them thoroughly. Then, the mixtures were centrifuged at 13000 rpm for 8 min to separate into two phases. The bottom organic phase was collected and upper aqueous solution was left. Four volumes of dichloromethane: methanol (2: 1, vol/vol) were added to upper aqueous solution, and repeated as above procedures for twice. The organic layers were put together, and dried under nitrogen. The dried lipids were dissolved by dichloromethane: isopropanol (1: 4, vol/vol), and subjected to LC-MS/MS analysis. Protein concentration was determined by Bradford assay to normalize the lipid content. The lipidomics data of immune cells was from Cellular Lipid Atlas^31^.

### Protein purification

PH-EGFP, PH-mCherry, EGFP–NT-Lys and mCherry–NT-Lys were purified as described previously with modification^62–64^. Plasmids were transformed into *E. coli* strain BL-21(DE3) respectively. Bacteria were grown in LB media in 37 °C shaking at 220 rpm until OD_600_ reached 0.6-0.8. PH-EGFP, PH-mCherry expression were induced with 0.4 mM isopropyl-β-d-thiogalactoside (IPTG), EGFP–NT-Lys and mCherry–NT-Lys were induced with 0.8 mM IPTG at 18 °C for 20 h shaking at 180 rpm. Bacteria was harvested by centrifugation at 3000 rpm for 30 min in 4°C, and were washed once with PBS. The supernatant was discarded and bacteria bodies were resuspended in 35 ml of lysis buffer (for PH, 25 mM Tris, 150 mM NaCl, 2 mM TCEP, pH = 7.4; for NT-Lys, 50 mM NaH_2_PO_4_/Na_2_HPO_4_, 300 mM NaCl, 10 mM imidazole, 2 mM TCEP, pH = 8.0). The bacteria suspension was disrupted by high-pressure homogenizer, and centrifuged at 13000 rpm for 30 min in 4°C. The pellets were discarded and supernatant was incubated with Ni-NTA agarose resin for 2 h in 4°C with gentle shaking. Resin binding proteins were eluted by elution buffer (for PH, 25 mM Tris, 150 mM NaCl, 200 mM imidazole, pH = 7.4; for NT-Lys, 20 mM NaH_2_PO_4_/Na_2_HPO_4_, 250 mM imidazole, 2 mM TCEP, pH = 7.4), and followed by anion-ion exchange on AKTA. The ion exchange buffer for PH: buffer A, 25 mM Tris, pH = 7.4, buffer B, 25 mM Tris, 1 M NaCl, pH = 7.4. Ion exchange buffer for NT-Lys: buffer A, 20 mM NaH_2_PO_4_/Na_2_HPO_4_, pH = 7.4, buffer B, 20 mM NaH_2_PO_4_/Na_2_HPO_4_, 1M NaCl, pH = 7.4. The fractions obtained after ion exchange column chromatography was determined by SDS PAGE separation and Coomassie blue staining. The target proteins were concentrated using an Amicon Ultra-15 Ultracel-10K centrifugal unit (Millipore), and concentrations were determined by the Bradford assay.

### aGUVs construction

Firstly, SLBs were made from small unilamellar vesicles (SUVs). For SUVs production, lipids (DOPC: SM: CHOL = 4: 4: 2) from chloroform stock were mixed in glass vials and dried under vacuum for 2 h. The dried lipids were resuspended with phosphate-buffered saline (PBS) to produce 10 mg mL^-1^ cloudy lipid solution, and an aliquot of 10 μL lipids solution was added into 150 μL SLBs buffer (10 mM HEPES, 150 mM NaCl, PH = 7.4). After 10 min tip-sonication, solution became clear, which indicated SUVs formation. SUVs solution was added to glass substrate in a home-made fluid cell with 2mM CaCl_2_, and incubated at 37 °C for 20 min. Fluid cell was moved to 65 °C, followed by extensive rinsing with pre-warmed SLB buffer (at 65 °C about 10 mL) to remove excess vesicles, and SLB formed on the glass. GUVs were made by PVA-assisted swelling. Briefly, 5% PVA dissolved in deionized water in 95 °C. 200 μL PVA was spread onto round glass slide, and heated at 50 °C for 30 min to solidify. 40 nmol lipids (DOPC: CHOL: PIP2 = 79: 20: 1 or DOPC: CHOL = 80: 20) from stocks were mixed and spread onto PVA coated glass slide. 500 μL buffer A (20 mM HEPES,100 mM NaCl, 100 mM sucrose, pH = 7.4) with 60 μg mL^-1^ PH-EGFP were added into fluid cell fitted with lipids coated glass. After incubation for 60 min at room temperature, pipetting GUVs solution with the tip cut pipette into tubes. aGUVs were made by hemifusion with modification^38^. 200 μL GUVs was took into chamber containing SLB, and then 100 μL buffer B (20 mM HEPES, 130 mM NaCl, 20 mM CaCl_2_, pH = 7.4) was added. After incubated at 50 °C for 10 min, chamber was cooled at room temperature for 20 min, and hemifusion was stopped by addition of 400 μL buffer C (20 mM HEPES, 145 mM NaCl, 6 mM Na_2_EDTA, pH = 7.4). To harvest aGUVs, a 1000-mL pipettor with tip cut, gently pipetting 200 μL up and down and keep the pipette tip 0.1-0.2 cm from the chamber bottom. In imaging assay, aGUVs were moved into buffer D (20 mM HEPES, 150 mM NaCl, pH = 7.4) to be settled down by gravity difference.

### Molecular dynamic simulation

All molecular dynamics simulations were performed using the GROMACS 2019.3 software package^65^. To access the time and length scales suitable for studying membrane phase separation and inter-leaflet coupling, we employed the Martini 2.2 coarse-grained (CG) force field^66^. This force field was specifically designed for lipid membrane simulations and provided an efficient balance between computational speed and accuracy.

All asymmetric membrane systems were constructed using the CHARMM-GUI tool^67^, which allows for the creation of complex multicomponent membrane models. To mimic the experimental conditions of aGUVs, we initially constructed two asymmetric membrane systems. The outer leaflet contained SM with either C16 or C24 acyl chains, DIPC (1,2-dilinoleoyl-sn-glycero-3-phosphocholine), and cholesterol at a molar ratio of 2: 2: 1. To account for the coexistence of SMs with different acyl chain lengths, we also constructed a mixed membrane system containing C16 SM, C24 SM, DIPC and cholesterol at a molar ratio of 3: 3: 3: 1. The inner leaflet of these systems was composed of DIPC, cholesterol, and PIP2 molecules at a molar ratio of 80: 15: 5 (FigureS4A). To assess the influence of unsaturated phospholipid identity, additional membrane systems were constructed by replacing DIPC with less unsaturated DOPC while keeping the other lipid components and molar ratios unchanged. To further extend our simulations to a more biologically relevant lipid environment, we constructed an asymmetric membrane model containing 48 distinct lipid species based on a previously reported lipid composition^39^. The lipid species and their respective molar fractions in each leaflet are listed in Supplementary Table 3. The membrane lateral size was set to 20 nm × 20 nm. After solvation with water molecules, Na^+^ and Cl^-^ ions were added to neutralize the system charge and achieve an ionic strength of 0.15 M. To prevent interference from ice crystal formation, which could affect lipid molecular dynamics, 10% of P4 water beads were randomly replaced by BP4 water beads with antifreeze properties^66^.

The system energy was initially minimized using the steepest descent method to eliminate unfavorable contacts in the initial conformation. Subsequently, a short simulation of 10 ns was conducted in the canonical ensemble (NVT), during which the lipid headgroups were restrained to allow solvent molecules to fully dissolve the membrane. The system was then equilibrated for 10 μs in the NPT ensemble. The temperature was maintained at 278 K using the Nosé-Hoover thermostat^68^, with a coupling constant of 1 ps. Pressure was kept constant at 1 bar using the semi-isotropic Parrinello-Rahman barostat^69^. A cutoff of 1.2 nm was applied for short-range interactions, and the Lennard-Jones potential was smoothly shifted to zero between 0.9 and 1.2 nm to reduce the cutoff noise. Periodic boundary conditions were applied in all three directions, with a time step of 20 fs and the neighbor list updated every 20 steps. Visualization and analysis of the simulation results were performed using the VMD 1.9.3 software^70^.

### Transfection and RNA interference

Plasmid DNA transfection of Raw264.7 cells was performed using JetOPTIMUS (Polyplus), HeLa cells were transfected with Neofect transfection reagent (Neofect Biotech). CALNP™ RNAi in vitro transfection reagent (D-Nano Therpeutics) was used to transfect siRNA. SiRNA sequences were as follows, and non-specific siRNA control was synthesized form TSINGKE Biological Technology. For HeLa cells, siCERS2#1: 5′- CGUUCGAUACUUCUUUGAG -3′; siCERS2#2: 5′- CAUCGUAAGAAUGACUGAA -3′; siCERS3#3: 5′- GCCUCAGAUCUCUAUAUCA -3′. For Raw cells, siCerS2#1: 5′- GGGCUGAUCUAGAAGACAA -3′; siCerS2#2: 5′- GGUUCUAUGACUUAAGGAA -3′; siCerS3#3: 5′- CCUCUGAUGUCAAGCGAAA -3′; siMsn: 5′- GGACGAGACAAAUACAAGACCCUGC -3′; siRaptor: 5′- GGUAGACUGGGAACAAGAA -3′; siRictor: 5′- GCCAAUCUUCAUGCUCUUAUU -3′; siSMS2: 5′- GGCUCUUUCUGCGUUACAA-3′.

### Quantitative real-time PCR

Raw264.7 cells were transfected with 40 nM siRNA for 48 h (siCerS, siMsn, siRaptor and siRictor) or 72 h (siSMS2), and total RNA was extracted using Trizol reagent (Magen). Complementary DNA (cDNA) was reverse transcribed using REVERSE Transcriptase (Takara). QPCR was performed by using Hieff® qPCR SYBR® Green Master Mix (Yeasen), and primers were listed in Supplementary Table 1.

### Phagocytosis assays

Cells were seeded into 24-well plates at 1.2×10^5^ cells per well, and incubated overnight. Biotin-BSA, PH-EGFP, EGFP-NT-Lys and IgG coated beads resuspended in Opti-MEM at cell: beads=1:1. Under the lipid rafts disruption, cells were incubated with beads in the presence of 10 mM MβCD, 10 μM 3oc or 10 μM Nystatin. For SM repletion after 0.5 IU mL^-1^ SMase treatment, cells were incubated with beads in the presence of 1 μg mL^-1^ C24 SM, C16 SM or EtOH. For *CerS2*, *Msn*, *Raptor* and *Rictor* targeted siRNA transfection, cells were incubated with beads 48 h post transfection. For SM genetically depletion, cells were treated with 30 μM SMS1-In-1 for 12 h at 60 h post SMS2 targeted siRNA transfection. For siRNA transfected cells, cells were pretreated with SM for 30 min (*SMS2* knockdown) or 1 h (*CerS2* knockdown), and then incubated with beads. Beads were centrifuged to the bottom of the wells at 900 g for 5 min at 4 °C. Then, cells were cultured on ice for 5 min before being moved into a 37 °C, 5% CO_2_ incubator. Then, cells were washed with PBS once before 4% PFA fixation for 10 min. After fixation, cells were directly labeled with 1:2000 streptavidin-PE (Jackson) for 2 h at room temperature. Due to the pH changes within the phagosome, the fluorescence of EGFP disappeared, thus, the step of streptavidin-PE staining can be omitted for EGFP coated beads. The fluorescent labeled beads were outside from cells, while internalized beads without fluorescent label. Phagocytosis efficiency was determined by beads internalized cells/beads contacted cells.

### Passive adsorption of proteins onto polystyrene beads

0.5 mL stock beads were washed with 0.1M borate buffer (pH = 8.5) for three times, and incubated with 150 μg mL^-1^ biotin-BSA in 0.5 mL borate buffer overnight at room temperature with gentle mixing. Beads were washed with PBS three times, and resuspended in 0.5 mL PBS and stored at 4 °C. For PH-EGFP and EGFP-NT-Lys coated beads, biotin coated beads were incubated with 200 μg mL^-1^ proteins; for IgG-label, biotin coated beads were incubated with 20 μg mL^-1^ mouse anti-BSA antibody to expose the Fc fragment.

### Cell membrane outer leaflet lipids exchange

Lipids exchange was described previously^71^. Briefly, the desired amount of C16 SM or C24 SM were dried successively under nitrogen and vacuum. Prewarmed DMEM were added to prepare multilamellar vesicles (MLVs) to a final concentration of lipids in 1 mM, and MαCD from a 400 mM stock solution dissolved in DPBS was added to the MLVs in the final concentration of 40 mM. Then, the mixture was incubated at 37°C for at least 90 min until the solution became clear. The SM-loaded MαCD was then filtered by 0.22 μm film, and added to PBS washed Raw264.7 cells. After incubation for 1 h at 37 °C, cells were washed with PBS for three times before phagocytosis.

### Western blotting assays

Cells were seeded in 1×10^6^ per well at 6-well plates the night before stimulation. Beads were diluted at the ratio of beads: cell = 2:1 in Opti-MEM with 10 μM MβCD or 10 μM 3oc, then added to cells. Plates were centrifuged at 500 g for 1 min, and incubated at 37 °C for indicated time. Cells were lysed with RIPA buffer containing PMSF (Solarbio), phosphatase inhibitor cocktail (Yeason). Cell lysates were subjected to SDS-PAGE and immunoblotted with indicated antibodies.

### Phosphoproteomics analysis

Raw264.7 cells in 10 cm dishes were treated with PH, NT-Lys and IgG coated beads in beads: cell = 3: 1 for 5 min at 37 °C. Each treatment has three replicates. Cells were washed with cold PBS for three times, and then being scraped from dish. The LC‒MS/MS analysis was conducted at Majorbio Bio-Pharm Technology Co. Ltd. (Shanghai, China). Sample preparation as follows. Cell pellets were quickly frozen in liquid nitrogen, and transferred to the grinding tube. Lysis buffer (8 M urea, 1% SDS, phosphatase inhibitor) was added, and mixed by freezer mixer. Cells were lysed by non-contact ultrasonic at 4 ℃ for 30 min and centrifuged at 14000 g for 15 min to collect supernatants. After determination of protein concentration, 800 μg protein were took, and added Triethylammonium bicarbonate buffer (TEAB) in the final concentration of 100 mM. Added Tri (2-carboxyethyl) phosphine (TCEP) to the final concentration of 10 mM, and reacted at 37 ℃ for 60 min. Then, 40 mM Iodoacetamide (IAM) were added and reacted at room temperature protected from light for 40 min. After being centrifuged at 10000 g for 20 min, the precipitations were collected and dissolved with 600 µL 100 mM TEAB. Added Trypsin to protein solution according to the enzyme: protein (m/m) = 1: 50 and enzymatic hydrolysis at 37 ℃ overnight. Peptides solution was vacuum dried and dissolved in 0.1% TFA. After desaulting by hydrophile-lipophile balance (HLB) column, peptides were dried again by vacuum concentrator. The loading buffer resuspended peptide segments, and incubated with magnetic bead for 1 h. After magnetic separation, the supernatants were removed, and beads were gently washed with sample buffer to remove unbound samples for three times. Then beads were washed with solution A (10%ACN and 0.2%TFA) for two additional times and washed with eluting buffer for 15 min, the supernatants were collected to be phosphorylated peptides solutions. 20% TFA was added in the solution to adjust acid to pH = 3, and then solution was desaulting and frozen dried. DIA was detected by dissolving the same amount of peptide with the sample buffer of mass spectrometry. The detection mode was positive ion, and the ion source voltage was set to 1.5 kV, MS and MS/MS were tested and analyzed by mass spectrometer, data acquisition mode: DIA. The mass spectrum scan range was set to 100-1700 m/z. Data acquisition software: Thermo Xcalibur 4.7 (Thermo). Analysis column information: uPAC High Throughptu column (75 μm×5.5 cm, Thermo). Chromatographic instrument: VanquishNeo (Thermo). Mass spectrometer: Astral (Thermo).

The data matrix generated by database searching was uploaded to the Majorbio cloud platform (https://cloud.majorbio.com) for further data analysis. Original data were preprocessed, including filling of missing values and data transformation. Kinase-substrate relationships for KSEA from PhosphoSitesPlus.

### Staining and imaging

For GUVs and aGUVs staining, vesicles were incubated with 50 μg mL^-1^ NT-Lys or 60 μg mL^-1^ PH-EGFP for 30 min at room temperature. For cell imaging, the cells were stained with DiD (1:100) and 50 μg mL^-1^ CTxB in complete culture media for 10 min at 37 °C or 50 μg mL^-1^ NT-Lys in DMEM for 30 min at 37 °C. For SM repletion experiments, SM (dissolved in EtOH) was diluted in FBS-free medium^72^, and added into SMase-treated HeLa cells. After incubation on the ice for 30 min, cells were stained by 50 μg mL^-1^ NT-Lys on the ice for 30 min. After incubation with beads for indicated times, cells were fixed with 4% PFA for 10 min and washed with 0.1% tween 20 PBS (PBST) for three times. Then, permeabilization with 0.1% Triton X-100 for 3 min at room temperature and washed three times, cells were blocked with 5% BSA for 1 h. After washed, cells were incubated with primary antibody at 4 °C overnight or room temperature for 2 h. Antibody labeled cells were washed and incubated with secondary antibodies (1:1000) and actin probe for 1 h at room temperature. After PBST washed three times, cells were preserved in PBS and observed by microscopy.

### Fluorescence microscopy

Confocal microscopy was carried out on Olympus FV1200 and Nikon A1RSiHD25. Structured illumination microscopy (SIM) was performed on AXR Multi-SIM. Confocal images were processed and deconvolved with Nikon NIS Elements software and FIJI. SIM images were processed with Zen software for calculation and channel alignment.

## Supplementary Information

**Figure S1.**
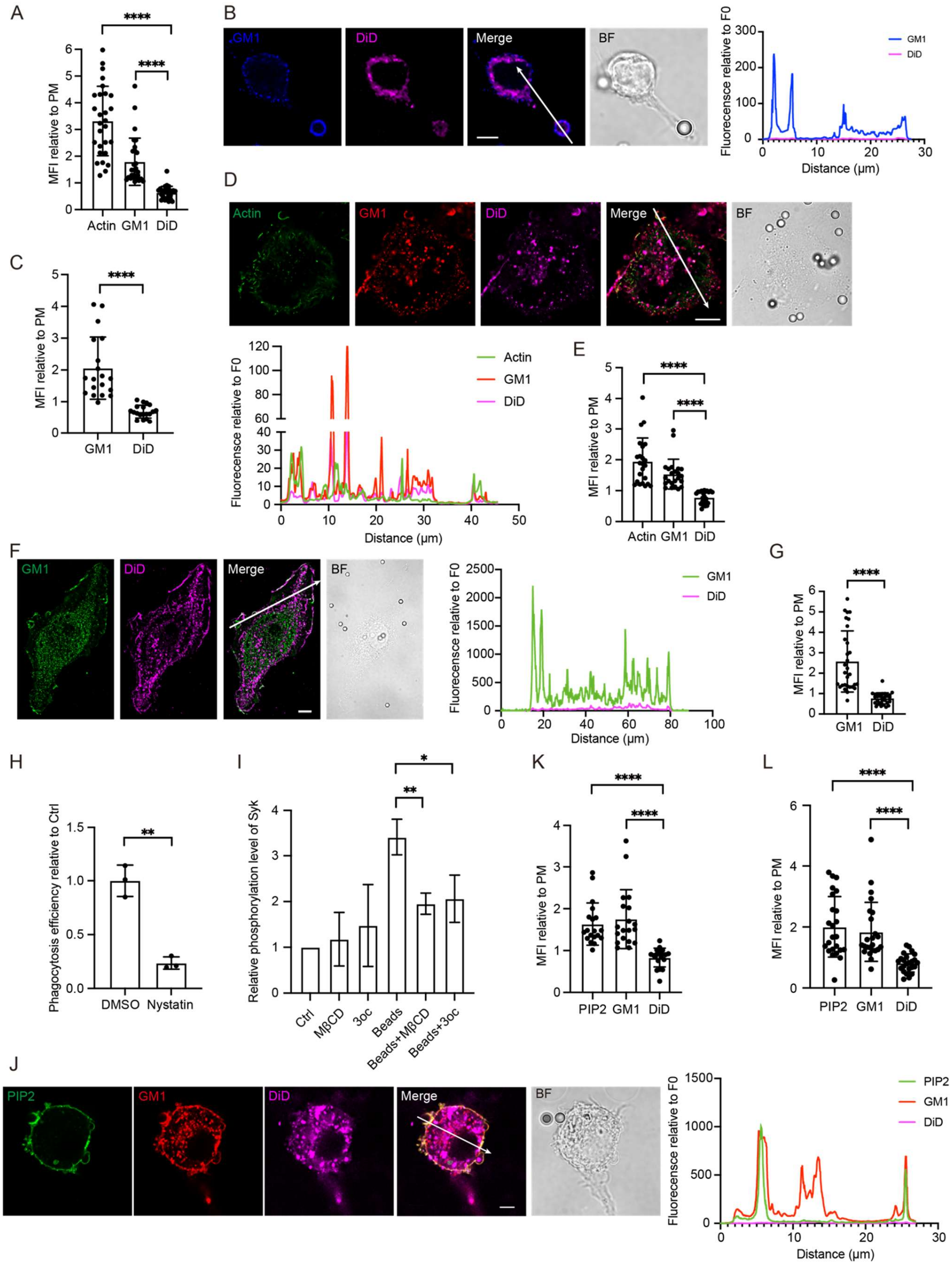
Lipid Rafts enrich in bead-contact region. A, Statistics of the ratio of according mean fluorescence intensity (MFI) in the particles to that in the plasma membrane for Figure 1B. n > 20 cells. B, Raw264.7 cells were labeled with DiD and then incubated with 3 μm polystyrene beads for 15 minutes. After fixation, cells were stained with anti-GM1 antibody and fluorescence secondary antibody. Fluorescence images were obtained by confocal microscopy. Scale bars, 5 μm. Right: Line profiles corresponding to the fluorescence intensities of lipid rafts and actin along an arrow crossing the membrane-contacted bead. C, Statistics of the ratio of according MFI in the particles to that in the plasma membrane for Figure S1B. n > 20 cells. D, Lipid rafts and actin were visualized in HeLa cells using CTxB and actin cytoskeleton staining (actin probe) respectively and DiD as non-raft control, followed by incubation with 3 μm polystyrene beads for 15 min. Confocal microscopy was used to capture fluorescence images. Scale bars, 10 μm. Bottom: Line profiles of fluorescence intensities corresponding to CTxB, actin and DiD along an arrow crossing the indicated phagocytic cups. E, Statistics of the ratio of according MFI in the particles to that in the plasma membrane for Figure S1D. n > 20 cells. F, HeLa cells were labeled with DiD and then incubated with 3 μm polystyrene beads for 15 minutes. After fixation, cells were stained with anti-GM1 antibody and fluorescence secondary antibody. Fluorescence images were obtained by confocal microscopy. Scale bars, 10 μm. Right: Line profiles corresponding to the fluorescence intensities of lipid rafts and actin along an arrow crossing the membrane-contacted bead. G, Statistics of the ratio of according MFI in the particles to that in the plasma membrane for Figure S1F. n > 20 cells. H, Raw264.7 cells were incubated with 3 μm polystyrene beads for 30 min in the presence of 10 μM Nystatin. Phagocytosis efficiency was examined and normalized to the DMSO treated control. n = 3 replicate wells. I, Phosphorylation levels of Syk in Figure 1F were quantified. N = 3 independent experiments. J, Raw264.7 cells expressing PH-EGFP (PIP2) were labeled with CTxB and incubated with 3 μm polystyrene beads for 15 minutes. Confocal microscopy was used to capture fluorescence images. Scale bars, 5 μm. Right: Line profiles corresponding to the fluorescence intensities of lipid rafts and PIP2 along an arrow crossing the phagocytic cups. K, Statistics of the ratio of according MFI in the particles to that in the plasma membrane for Figure S1J. n > 20 cells. L, Statistics of the ratio of according mean fluorescence intensity (MFI) in the particles to that in the plasma membrane for Figure 1G. n > 20 cells.

**Figure S2.**
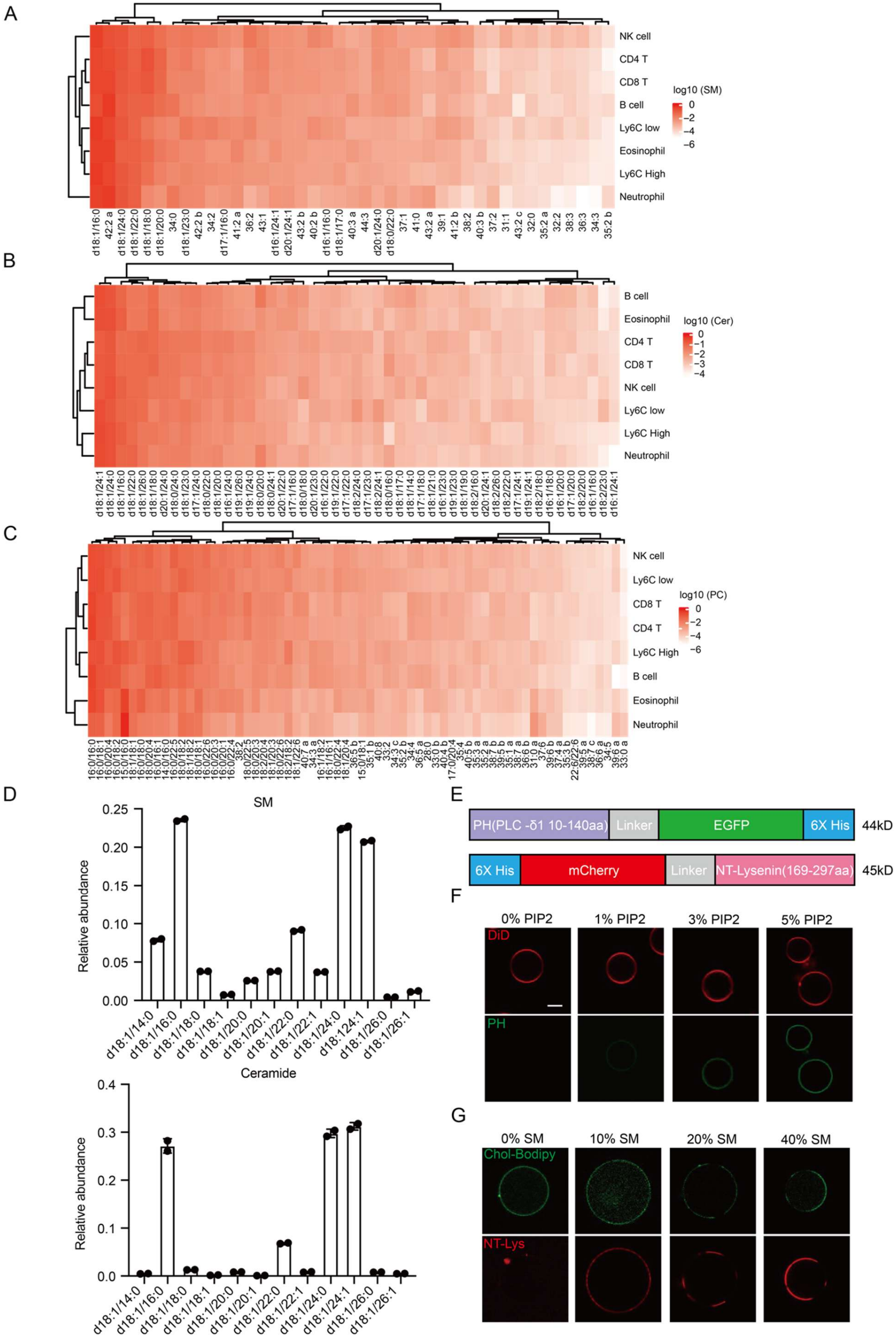
Lipid Species Analysis and probe preparation. A, B, C, Lipid extracts from mouse primary microphages were analyzed by LC-MS/MS. Relative abundance of different SM (A), Cer (B) and PC (C) species were calculated. The relative abundance of each acyl chain species was determined by summing the intensities of all species and normalizing to the intensity of specific acyl chain. n ≥ 8 samples. D, Lipid extracts from Raw264.7 cells were analyzed by LC-MS/MS. Relative abundance of different SM (upper) and ceramide (lower) species were calculated. The relative abundance of each acyl chain species was determined by summing the intensities of all species and normalizing to the intensity of specific acyl chain. n = 2 samples. E, Schematic diagram of PH-EGFP and mCherry-NT-Lys plasmids used for protein expression and purification. F, Giant unilamellar vesicles (GUVs) containing different concentrations of PIP2 were stained with 60 μg mL^-1^ PH-EGFP for 30 min, and fluorescence of PH-EGFP was observed by confocal microscopy. Scale bar, 5 μm. G. GUVs containing different concentrations of SM were stained with 50 μg mL^-1^ mCherry-NT-Lys, for 30 min, and fluorescence of probe was observed by confocal microscopy. Scale bar, 5 μm.

**Figure S3.**
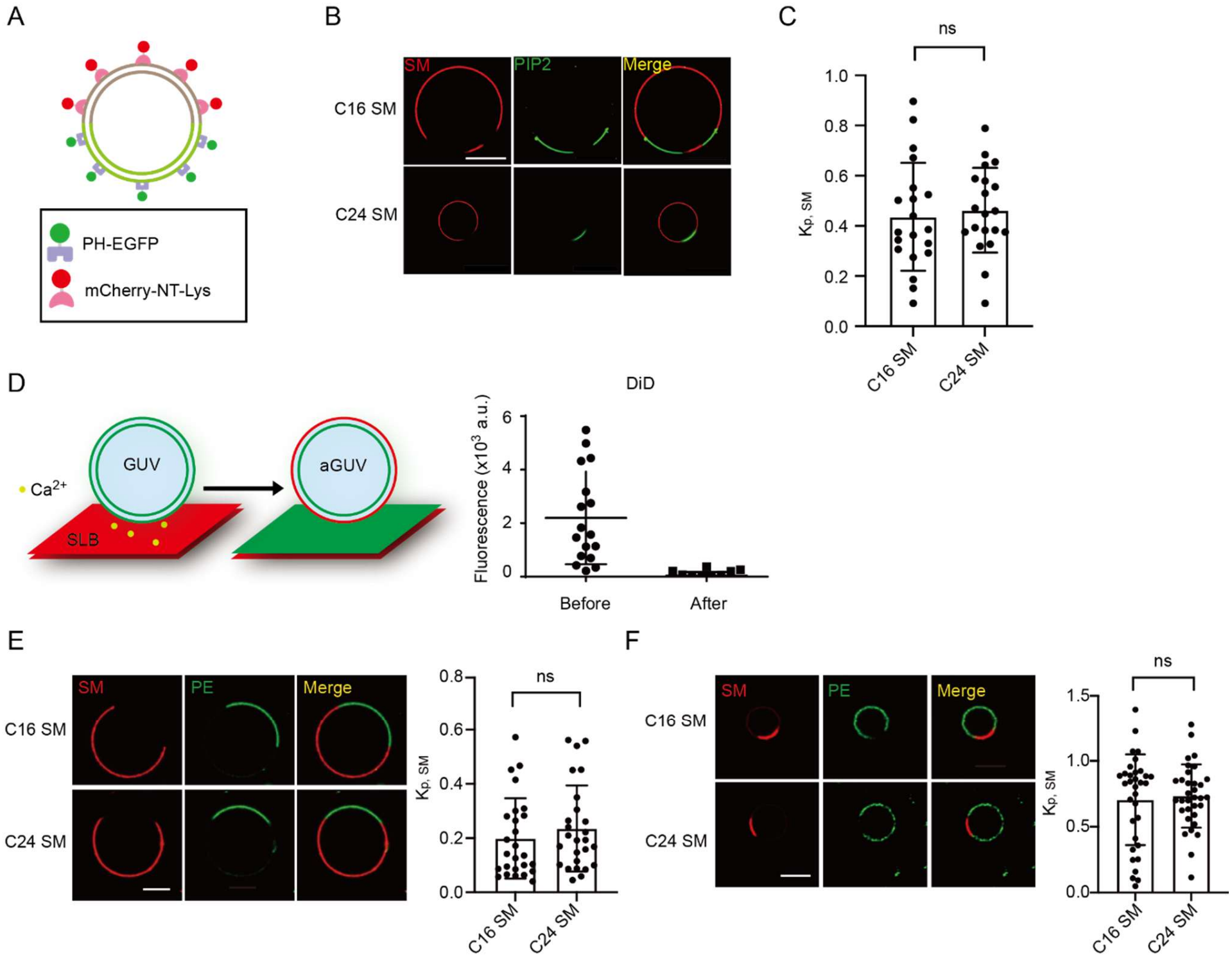
SM and PIP2 distribution in GUVs and construction of aGUVs. A, Schematic diagram of symmetric GUVs with SM and PIP2 labeled. Outer leaflet PIP2 were labeled by PH-EGFP, and outer leaflet SM were stained with mCherry-NT-Lys. B, GUVs composed of C16 or C24 SM (40%), DOPC (39%), Cholesterol (20%), and PIP2 (1%) were labeled with 60 μg mL^-1^ PH-EGFP and 50 μg mL^-1^ mCherry-NT-Lys. Distributions of SM and PIP2 were observed by confocal microscopy. Scale bars, 5 μm. C, The partition coefficient (Kp, raft) for symmetric GUVs was calculated by measuring the intensity of PH-EGFP in SM-enriched domains and dividing by the intensity in non-SM domains. n = 20 GUVs from 3 independent experiments. D, aGUVs were constructed by hemifusion of cholesterol-BODIPY (green) labeled GUVs and DiD (red) containing SLBs. DiD from SLBs located at the outer leaflet and cholesterol-BODIPY in the inner leaflet in aGUVs. The outer leaflet fluorescent lipids (DiD) were quenched with 5 μM dithionite. The fluorescence of DiD was measured before and after quenching. n = 17 and n = 19 GUVs from pre- and post-quench measurements. E, GUVs composed of C16 or C24 SM (40%), DOPC (39%), Cholesterol (20%), and NBD-PE (1%) were labeled with 50 μg mL-1 mCherry-NT-Lys. Distributions of SM and PE were observed by confocal microscopy. Scale bars, 5 μm. Right: The partition coefficient (Kp, raft) for symmetric GUVs was calculated by measuring the intensity of PH-EGFP in SM-enriched domains and dividing by the intensity in non-SM domains. n = 26 GUVs from 3 independent experiments. F, Asymmetric GUVs with NBD-PE in the inner leaflet and either C16 SM (upper) or C24 SM (lower) in the outer leaflet were settled down in imaging buffer. The distribution of PE following SM phase separation was examined by confocal microscopy. Scale bars, 5 μm. Right: D. The partition coefficient (Kp, raft) for asymmetric GUVs was calculated. Kp, raft was determined by the intensity of NBD-PE in SM-enriched domains divided by the intensity in non-SM domains. n = 33 aGUVs from 3 independent experiments.

**Figure S4.**
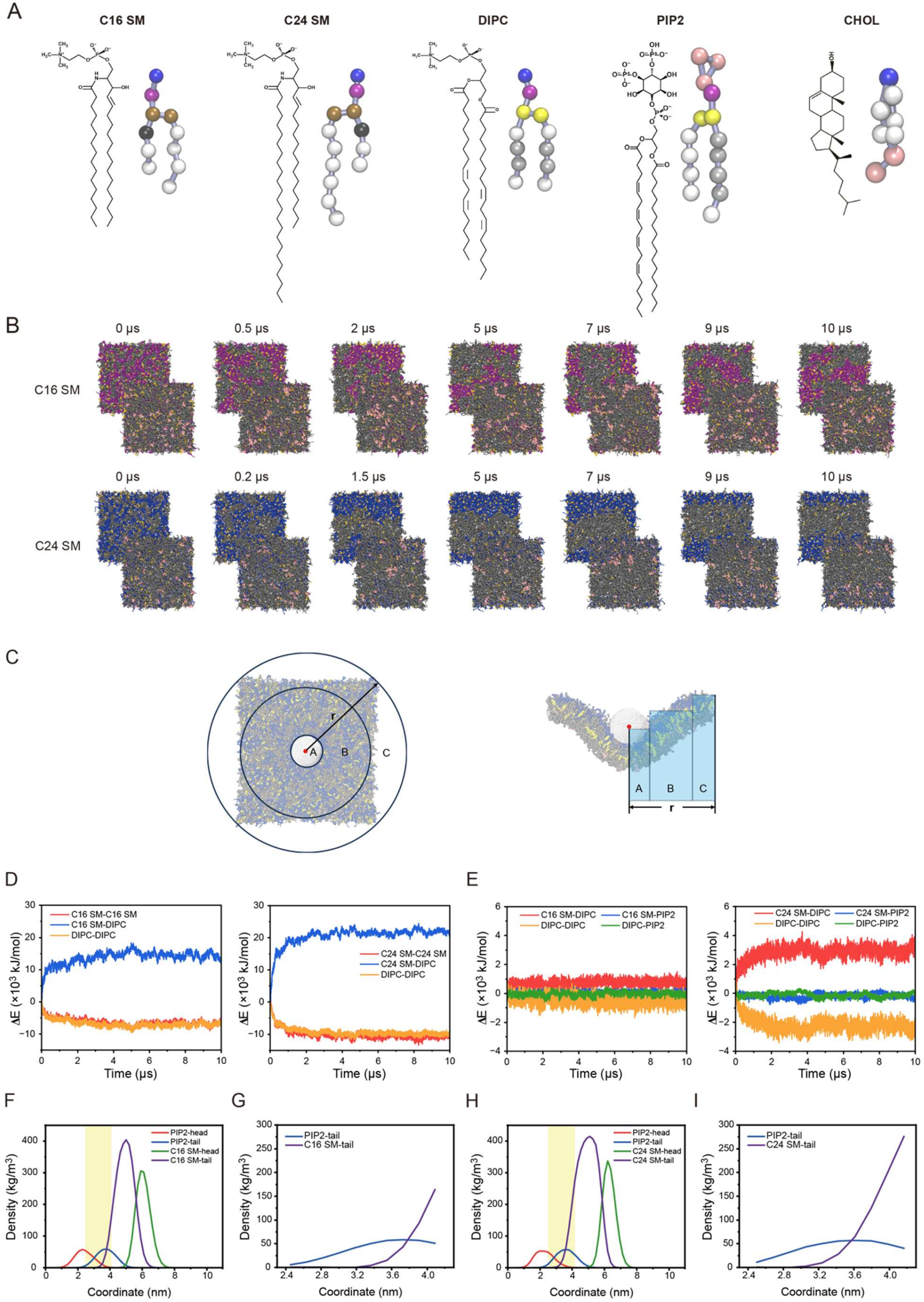
Models of component molecules and additional simulation results on membrane phase separation. A, Models of component molecules used in the simulation: C16 SM, C24 SM, cholesterol, DIPC (distearoyl-sn-glycero-3-phosphocholine), and PIP2. B, Time sequences of simulated snapshots in C16 SM (upper) and C24 SM (lower) systems showing phase separation states in the outer leaflet and PIP2 distribution in the inner leaflet. C, Diagram of radial enrichment analysis, in which the projection of the bead center onto the membrane plane was used as the origin and lipid headgroups were assigned to distinct regions according to their two-dimensional radial distance r. The number of each lipid in each region was counted to calculate its local mole fraction, which was then normalized by the average mole fraction in the distal flat membrane region to obtain the radial enrichment index, E(r). A represents the bead region, B is the membrane invagination region around bead, and C is the distant flat region. D, Time evolutions of the intra-leaflet interaction energy change between component molecules in the outer leaflet of C16 (left) and C24 (right) SM systems. Output once every 1 ns, with 10,000 values per group. E, Time evolutions of the inter-leaflet interaction energy between component molecules in the C16 (left) and C24 (right) SM systems. Output once every 1 ns, with 10,000 values per group. F, Density distribution of the head base and tail of PIP2 and C16 SM along the z-coordinate. G, Enlargement of the shaded portion of Figure S4E. H, Density distribution of the head base and tail of PIP2 and C24 SM along the z-coordinate. I, Enlargement of the shaded portion of Figure S4G. Data in Figure S4E-H were statistically averaged over the last 500 ns of the simulation.

**Figure S5.**
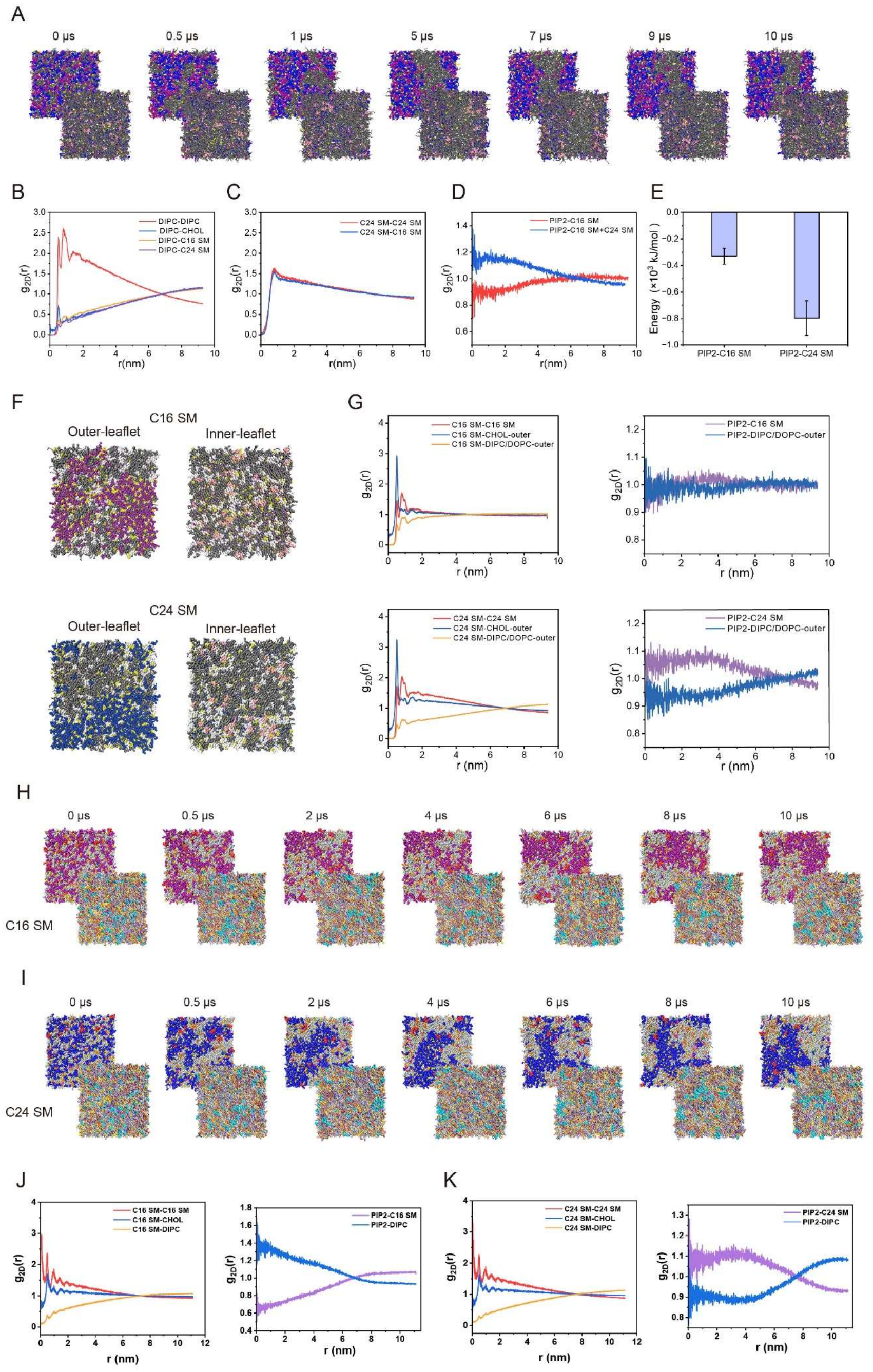
Phase separation and interleaflet coupling in membrane systems with different lipid compositions. A, Time sequences of simulation snapshots showing phase separation in the outer leaflet and PIP2 distribution in the inner leaflet of the mixed C16 SM and C24 SM membrane system. B, 2D RDF of DIPC with lipid components in the outer leaflet of the mixed C16 SM and C24 SM membrane system. The grid width is 0.01 nm, with 928 values per group. C, 2D RDFs of C24 SM with C24 SM and C16 SM in the outer leaflet of the mixed membrane system. The grid width is 0.01 nm, with 928 values per group. D, 2D RDFs between PIP2 in the inner leaflet and SM in the outer leaflet of the C16 SM system and the mixed C16 SM and C24 SM system. The grid width is 0.01 nm, with 928 values per group. E, Comparison of interaction energies produced by PIP2 with C16 SM and C24 SM molecules in the outer leaflet of the mixed membrane system. Output once every 1 ns, averaging 500 values per group. F, Simulated snapshots showing the equilibrium structures of DOPC-containing membranes, which were used as complementary systems to exclude the potential influence of DIPC on the results. G, 2D RDFs of SM and other components in the outer leaflet (left), 2D RDF of PIP2 in the inner leaflet with SM in the outer leaflet (right). The grid width is 0.01 nm, with 937 values for the C16 SM system (upper) and 939 values for the C24 SM system (lower). H-I, Time sequences of simulation snapshots showing outer-leaflet phase separation and inner-leaflet PIP2 distribution in membrane models comprising 48 distinct lipid species with C16 SM (H) or C24 SM (I). J-K, 2D RDFs of SM with lipid components in the outer leaflet (left) and between inner-leaflet PIP2 and outer-leaflet lipid components (right) in the C24 SM (J) and C16 SM (K) membrane systems. The grid width is 0.01 nm, with 1,114 values for the C24 SM system and 1,112 values for the C16 SM system.

**Figure S6.**
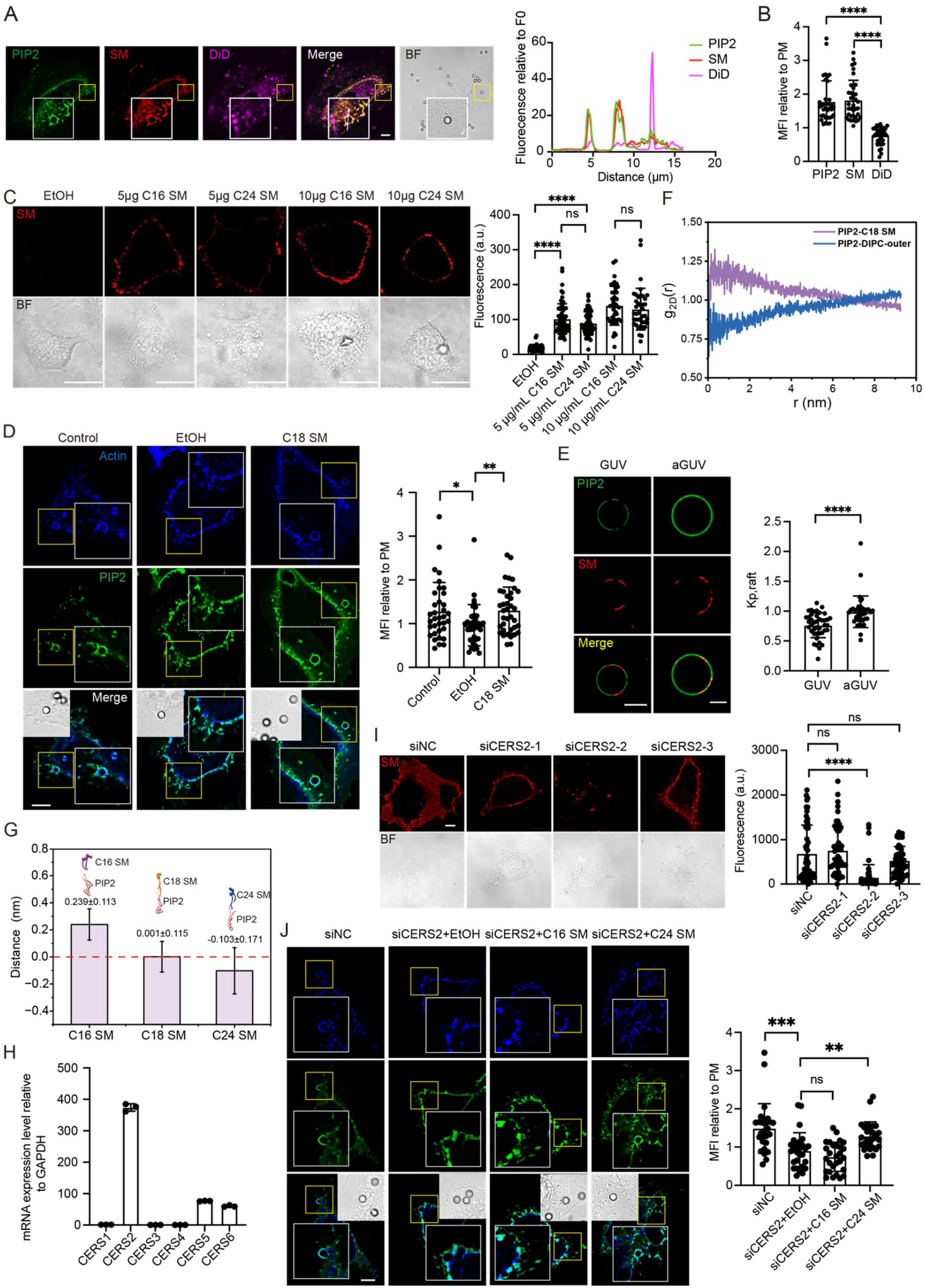
SM contribute to PIP2 enrichment in particle contact sites. A, HeLa cells expressing PH-EGFP (PIP2) were stained with 50 μg mL^-1^ mCherry-NT-Lys-(SM) and DiD, and then incubated with 3 μm polystyrene beads for 20 min. The amplified region shows the bead contact area. Scale bars, 5 μm. Right: Statistics of the ratio of according fluorescence intensity in the particles to that in the plasma membrane. n > 15 cells. B, Statistics of the ratio of according fluorescence intensity in the particles to that in the plasma membrane for Figure S6A. n > 20 cells. C, HeLa cells were untreated or treated with 0.5 IU mL^-1^ SMase for 30 min, and then stained with 50 μg mL^-1^ mCherry-NT-Lys. Scale bars, 5 μm. Right, fluorescence intensity of mCherry-NT-Lys was measured. n > 60 cells. D, HeLa cells expressing PH-EGFP and Lifeact-BFP were treated with SMase (0.5 IU mL^-1^) for 30 min and then reloaded with 10 μg mL^-1^ C18 SM or EtOH, and PBS as non-SMase control. Cells were incubated with 3 μm polystyrene beads for 20 min, and the distribution of PIP2 was observed by confocal microscopy. Amplified regions show bead contact areas. Scale bars, 10 μm. Right: MFI of PH-EGFP at bead-cell contact sites relative to the PM was measured for Figure S6D. n = 35, 37, and 37 beads for Control, EtOH, and C18 SM groups, respectively. Statistical comparisons: \*\*\**p* < 0.001, \**p* < 0.05, ns *p* > 0.05 (*t*-test). E, Symmetric GUV with PIP2 and C18 SM in both leaflets and asymmetric GUVs with PIP2 in the inner leaflet and either C18 SM were made, and observed by confocal microscopy. Scale bars, 5 μm. Right: The partition coefficient (Kp, raft) for GUVs was calculated. Kp, raft was determined by the intensity of PH-EGFP in SM-enriched domains divided by the intensity in non-SM domains. n = 42 symmetric GUV and n = 38 aGUVs from 3 independent experiments. Statistical comparisons: \*\*\**p* < 0.001, \**p* < 0.05, ns *p* > 0.05 (*t*-test). F, 2D RDF of PIP2 in the inner leaflet with SM in the outer leaflet in C18 SM system. The grid width is 0.01 nm, with 927 values per group. G, Average distance between the terminal coarse-grained beads of SM and PIP2. The atomic coordinates were extracted from the last 500 ns of the full simulation trajectory, and a total of 500 frames were analyzed. The inset presents representative simulation snapshots from each system, showing the close contact between one SM molecule and one PIP2 molecule at the bilayer midplane. H, The CERS expression levels of HeLa cells were assessed by RT-qPCR and normalized to GAPDH. n = 3 replicate wells. I, HeLa cells were transfected with *CERS2* siRNA for 48 h and stained with mCherry-NT-Lys. Right: The fluorescence of mCherry-NT-Lys was captured by confocal microscopy and fluorescence intensity was measured. n > 50 cells. J, HeLa cells were transfected with siRNA targeting to *CERS2* or negative control (siNC), and 24 h post transfection, cells were transfected with PH-EGFP and Lifeact-BFP for another 24 h. Cells were reloaded with 10 μg mL^-1^ EtOH, C16 SM or C24 SM, and then incubated with 3 μm polystyrene beads for 20 min. The distribution of PIP2 was observed by confocal microscopy, and amplified regions show bead contact areas. Scale bars, 10 μm. Right: MFI of PH-EGFP at bead-cell contact sites relative to the PM was measured. n = 27, 27, 28 and 27 beads for NC, EtOH, C16 SM and C24 SM groups, respectively. Statistical comparisons: \*\*\**p* < 0.001, \**p* < 0.05, ns *p* > 0.05 (*t*-test).

**Figure S7.**
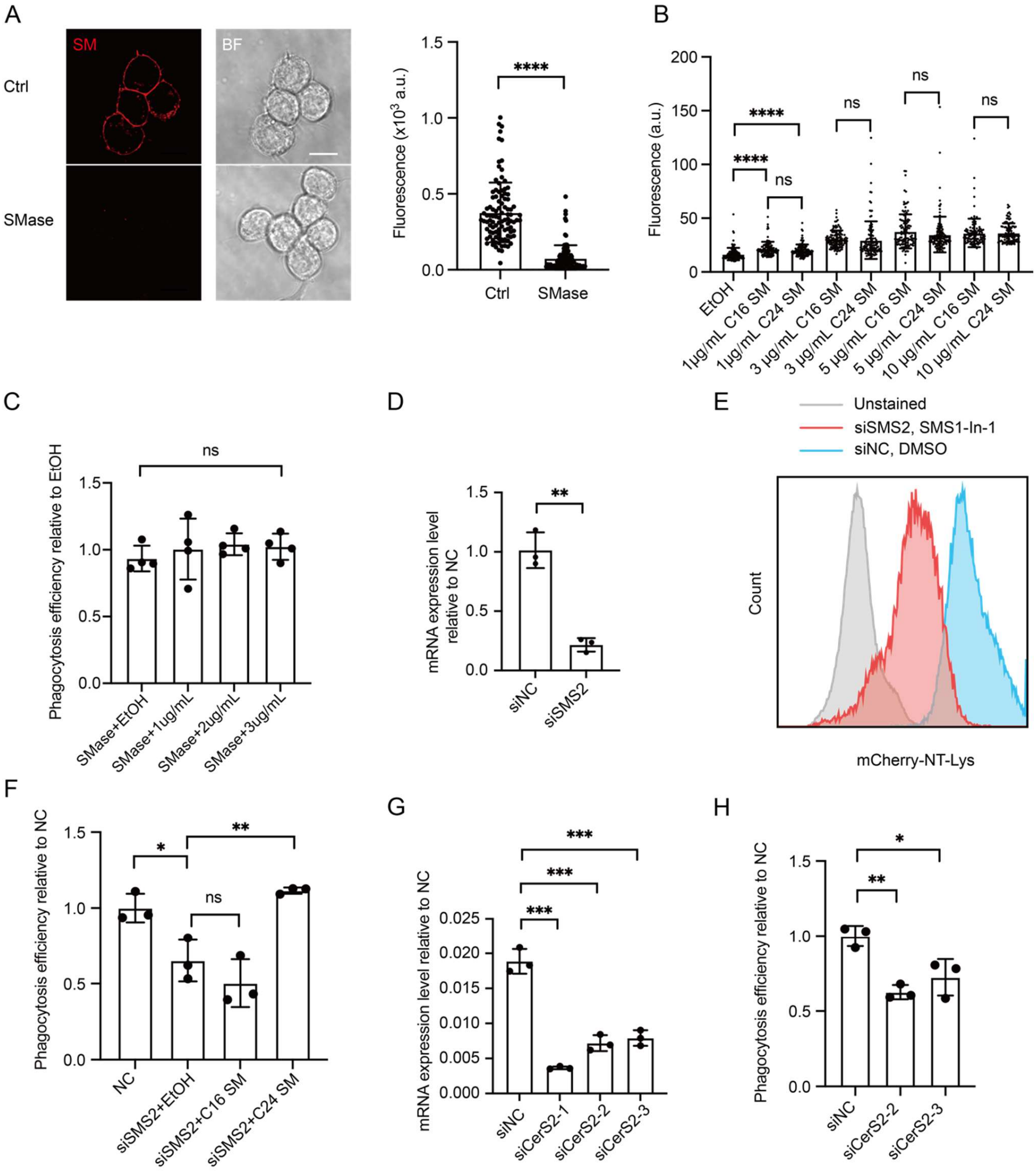
C24 SM involved in phagocytosis. A, Raw264.7 cells were untreated or treated with 0.5 IU mL^-1^ SMase and then stained with 50 μg mL^-1^ mCherry-NT-Lys. Scale bars, 5 μm. Right, the fluorescence of mCherry-NT-Lys was captured by confocal microscopy and fluorescence intensity was measured. n > 100 cells. B, C16 and C24 SM were reloaded into SMase-treated cells at indicated concentrations for 30 min, and the fluorescence intensity of mCherry-NT-Lys was measured. n > 100 cells. C, Raw264.7 cells were treated with 0.5 IU mL^-1^ SMase for 30 min and incubated with 3 μm beads for 30 min in the presence of C16 SM at indicated concentrations. Phagocytosis efficiency was examined and normalized to control. n = 4 replicate wells. D, Raw264.7 cells were transfected with *SMS2*-targeted siRNA for 72 h, and mRNA levels of *SMS2* were analyzed by RT-qPCR. n = 3 replicate wells. E, Raw264.7 cells were treated with 30 μM SMS1-In-1 for 12 h at 60 h post *SMS2*-targeted siRNA transfection. SM in the cell membrane was stained with 50 μg mL^-1^ mCherry-NT-Lys and detected by flow cytometry. F, Raw264.7 cells were treated with 30 μM SMS1-In-1 for 12 h at 60 h post *SMS2*-targeted siRNA transfection. Cells were repleted with 1 μg mL^-1^ C16 or C24 SM for 30 min and then incubated with 3 μm beads for 30 min. Phagocytosis efficiency was examined and normalized to NC. n = 3 replicate wells. G, Raw264.7 cells were transfected with *CerS2*-targeted siRNA for 48 h, and mRNA levels of *CerS* were analyzed by RT-qPCR. n = 3 replicate wells. H, Raw264.7 cells were transfected with *CerS2*-targeted siRNA for 48 h, and incubated with 3 μm beads for 30 min. Phagocytosis efficiency was examined and normalized to NC. n = 3 replicate wells.

**Figure S8.**
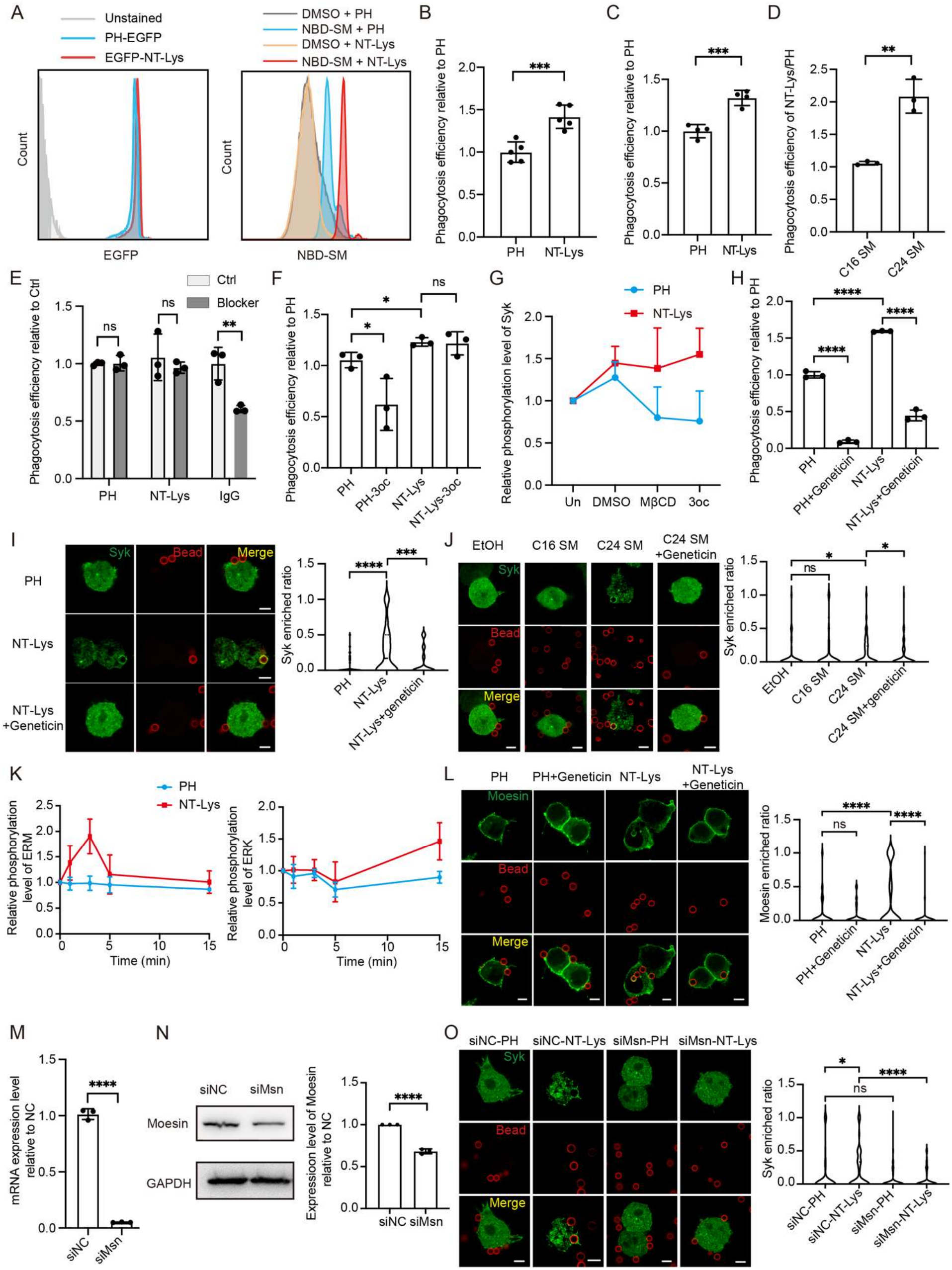
Clustering SM promote phagocytosis efficiency. A, 3 μm polystyrene beads were coated with PH-EGFP (blue) or EGFP-NT-Lys (red), and protein coating efficiency was measured by flow cytometry. Unstained (gray) beads as control. B, C, DC2.4 cells (B) and primary bone marrow derived macrophages (C) were incubated with PH or NT-Lys coated 3 μm polystyrene beads for 30 min. Phagocytosis efficiency was examined and normalized to PH coated beads. n = 5 replicate wells for DC2.4 cells and n = 4 replicate wells for primary macrophages. D, Outer leaflet lipids of Raw264.7 cells were exchange with 1mM C16 SM or C24 SM by 40 mM MαCD, and phagocytosis efficiency of NT-Lys and PH coated beads was examined. The ratio of phagocytosis efficiency between NT-Lys and PH was calculated. n = 3 replicate wells. E, Raw264.7 cells were incubated with PH, NT-Lys or IgG coated 3 μm beads for 30 min in the presence of FcR blocker. Phagocytosis efficiency was measured and normalized to PH coated beads. n = 3 replicate wells. F, Raw264.7 cells were incubated with PH and NT-Lys coated 3 μm beads for 30 min in the presence of 10 μM 3oC, and phagocytosis efficiency was examined and normalized to PH coated beads. n = 4 replicate wells. G, Phosphorylation levels of Syk in Figure 6E were quantified. N = 3 independent experiments. H, Raw264.7 cells were incubated with PH and NT-Lys coated 3 μm beads for 30 min in the presence of 5 mM Geneticin, and phagocytosis efficiency was examined and normalized to PH coated beads. n = 3 replicate wells. I, Left: Syk-EGFP expressing Raw264.7 cells were incubated with PH or NT-Lys coated 3 μm beads in the presence of 5 mM Geneticin for 15 min and fixed. Confocal was used to obtain fluorescence images. Scale bars, 5 μm. Right: Syk enrichment ratio was calculated and determined by the number of Syk-recruited beads divided by the total number of beads attached to the cells, n > 60 cells for each groups. J, Left: Syk-EGFP expressing Raw264.7 cells were treated with 0.5 IU mL^-1^ SMase for 30 min, and then supplement with EtOH, C16 SM or C24 SM. Cells were incubated with PH or NT-Lys coated 3 μm beads with blank control or in the presence of 5 mM Geneticin for 15 min and fixed. Confocal was used to obtain fluorescence images. Scale bars, 5 μm. Right: Syk enrichment ratio was calculated and determined by the number of Syk-recruited beads divided by the total number of beads attached to the cells, n > 100 cells for each group. K, Phosphorylation levels of ERM and Erk in Figure 6H were quantified. N = 3 independent experiments. L, Left: Raw264.7 cells were incubated with 3 μm PH- or NT-Lys coated beads in the presence of 5mM Geneticin for 15 min and fixed. Moesin was visualized with antibodies, and confocal was used to obtain fluorescence images. Scale bars, 5 μm. Right: Moesin enrichment ratio was calculated and determined by the number of Moesin-recruited beads divided by the total number of beads attached to the cells, and n > 100 for each group. M, Raw264,7 cells were transfected with *Msn*-targeted siRNA for 48 h, and mRNA expression of *Msn* was quantified by RT-qPCR. n = 3 replicate wells. N, Raw264.7 cells were transfected with si*Msn* for 48 h, and Moesin expression was analyzed by western blot. Right: Statistics of Moesin expression level normalized to NC. N = 3 independent experiments. O, Left: Syk-EGFP expressing Raw264.7 cells were transfected with siRNA targeting *Msn* for 48 h, and incubated PH or NT-Lys coated beads for 15 min and fixed. Confocal was used to obtain fluorescence images. Scale bars, 5 μm. Right: Syk enrichment ratio was calculated and determined by the number of Syk-recruited beads divided by the total number of beads attached to the cells, n > 100 cells for each group. Statistical comparisons: \*\*\**p* < 0.001, \**p* < 0.05, ns *p* > 0.05 (*t*-test).

**Figure S9.**
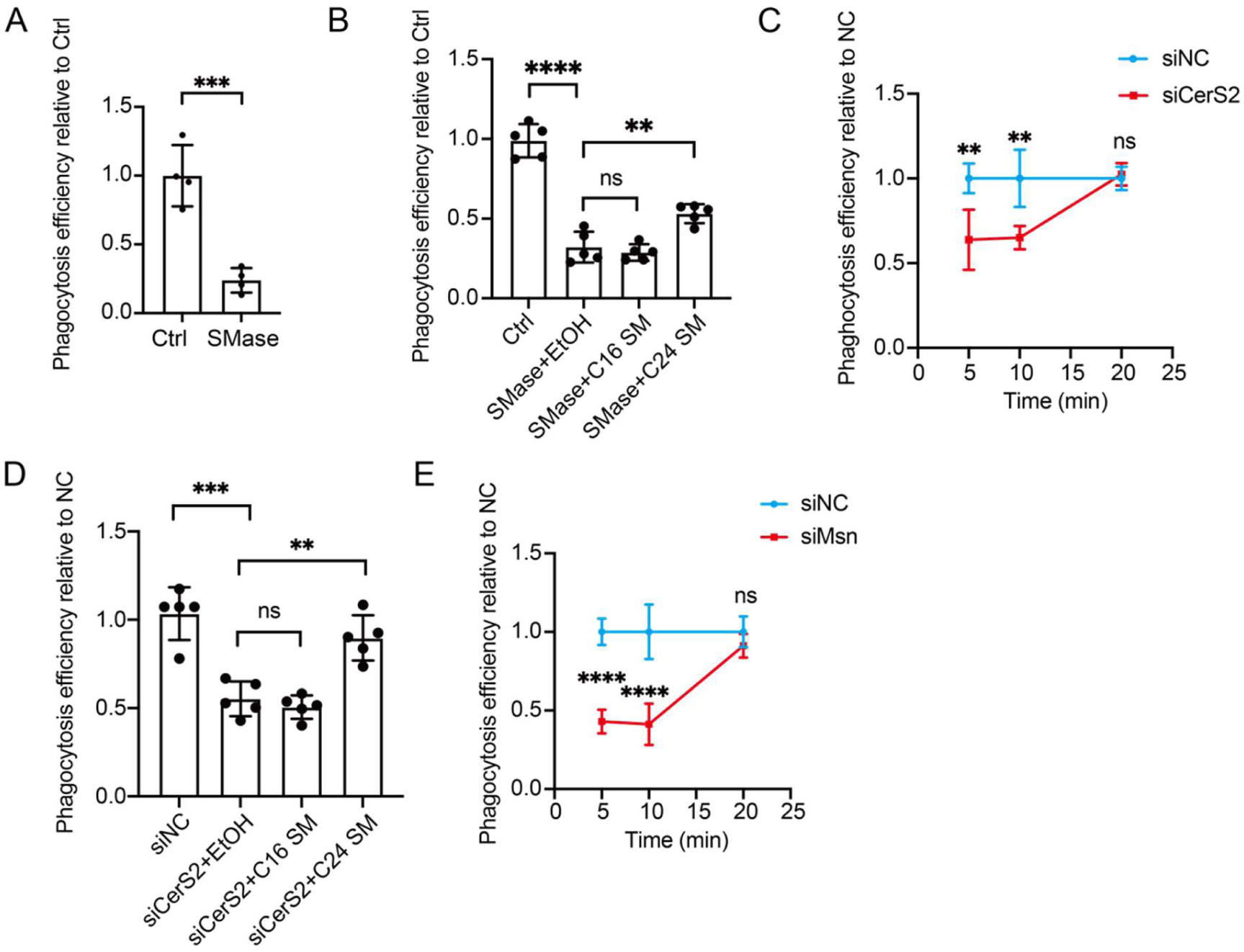
C24 SM-PIP2 axis involved in receptor-mediated phagocytosis. A, Raw264.7 cells were treated with 0.5 IU mL^-1^ SMase for 30 min, and incubated with 3 μm IgG coated polystyrene beads for 5 min. Phagocytosis efficiency was detected and normalized to control. n = 4 replicate wells. B, Raw264.7 cells were treated with 0.5 IU mL^-1^ SMase, and incubated with 3 μm IgG coated beads for 5 min in the presence of 1 μg mL^-1^ C16 or C24 SM. Phagocytosis efficiency was examined and normalized to control. n = 5 replicate wells. C, Raw264,7 cells were transfected with *CerS*-targeted siRNA for 48 h, and incubated with 3 μm IgG coated beads for 5 min. Phagocytosis efficiency was measured and normalized to NC. n = 4 replicate wells. D, Raw264,7 cells were transfected with *CerS*-targeted siRNA for 48 h, and repleted with 1 μg mL^-1^ C16 or C24 SM for 1 h. Cells were incubated with 3 μm IgG coated beads for 5 min, and phagocytosis efficiency was examined and normalized to control. EtOH treatment as control. n = 5 replicate wells. E, Raw264,7 cells were transfected with *Msn*-targeted siRNA for 48 h, and incubated with 3 μm IgG coated beads for indicated times. Phagocytosis efficiency was examined and normalized to NC. n = 9 replicate wells from 3 independent experiments.

**Figure S10.**
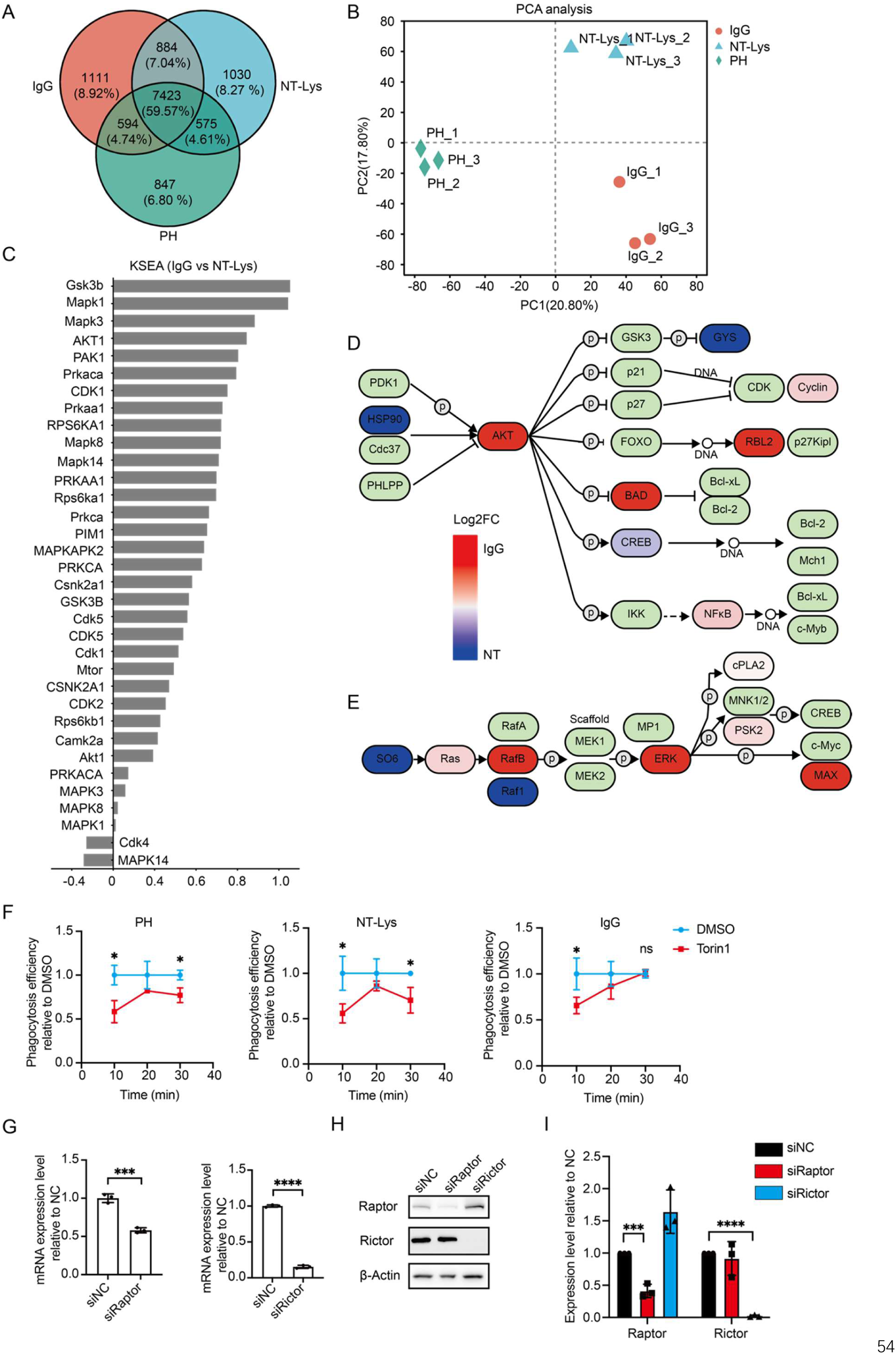
Receptor mediated faster signaling than lipids. A, Venn diagram showing the different phosphorylated sites from PH, NT-Lys, and IgG treatments. PH, green; NT-Lys, blue; IgG, red. B, Principal Component Analysis (PCA) was conducted on phosphorylated sites from phosphoproteomics, and the top 2 PCA showed in the diagram. C, Differential phosphorylation sites generated from IgG *vs.* NT-Lys were subjected to KSEA. Kinases with a positive z-score are considered activated, while those with a negative z-score are inhibited. Kinases with no significant differences are shown in gray. D, E, Specifical phosphorylated sites in IgG (red) and NT-Lys (blue) coated beads stimulation mapped into PI3K (D) and MAPK (E) signal transduction pathways. Phosphorylation events in green were not detectable in beads stimulations. F, Raw264.7 cells were pretreated with Torin1 for 1 h and incubated with PH, NT-Lys, or IgG coated beads for indicated times. Phagocytosis efficiency was analyzed and normalized to PH coated beads. n = 3 replicate wells. G, Raw264.7 cells were transfected with siRNA for 48 h, and mRNA expression of *Raptor* and *Rictor* was quantified by RT-qPCR. n = 3 replicate wells. H, Raw264.7 cells were transfected with indicated siRNAs for 48 h, and subjected to western blot analysis. I, Statistics of Raptor and Rictor expression level in panel H. N = 3 independent experiments.

**Supplementary table 1.**
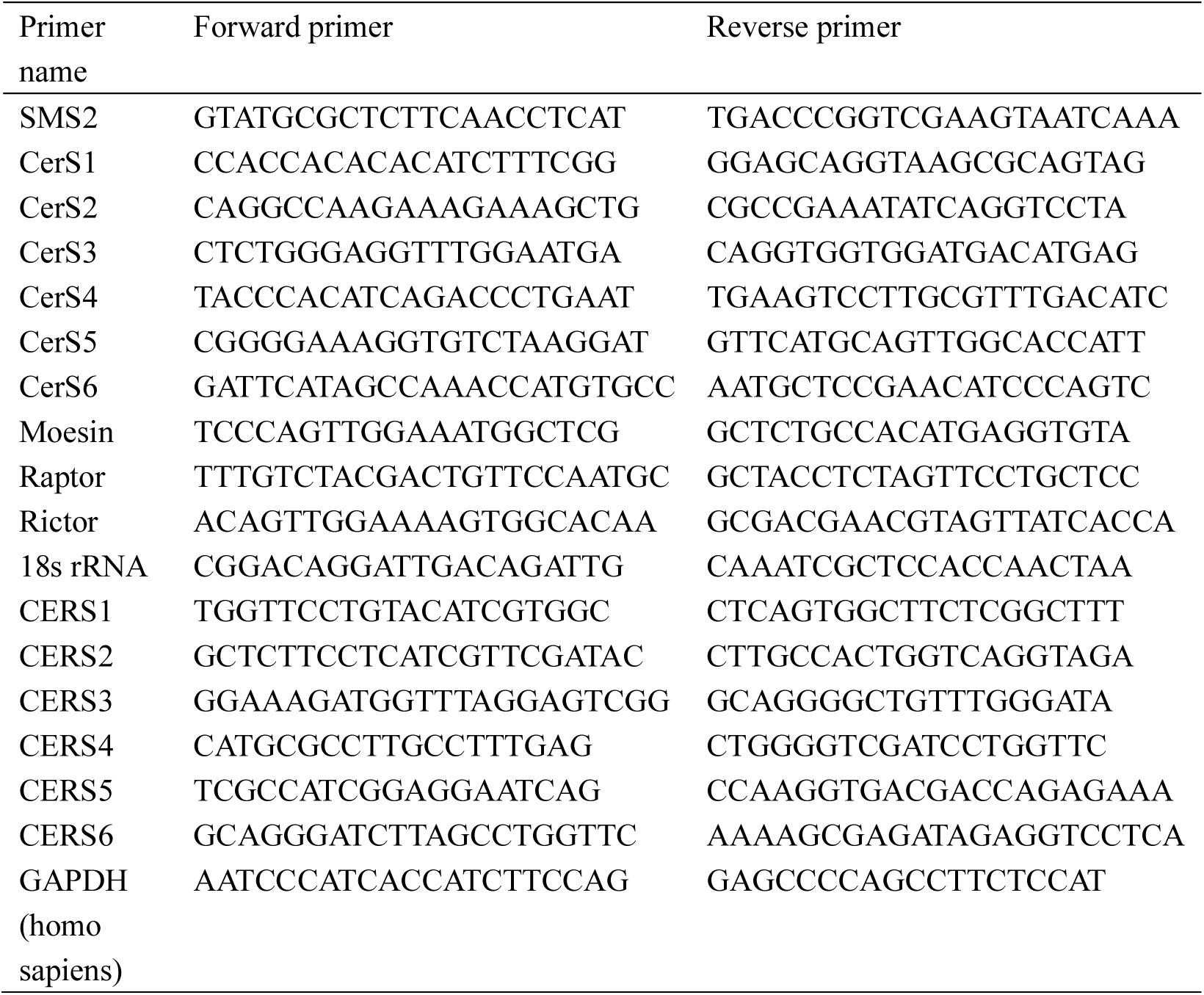
Primers for qPCR.

**Supplementary table 2.**
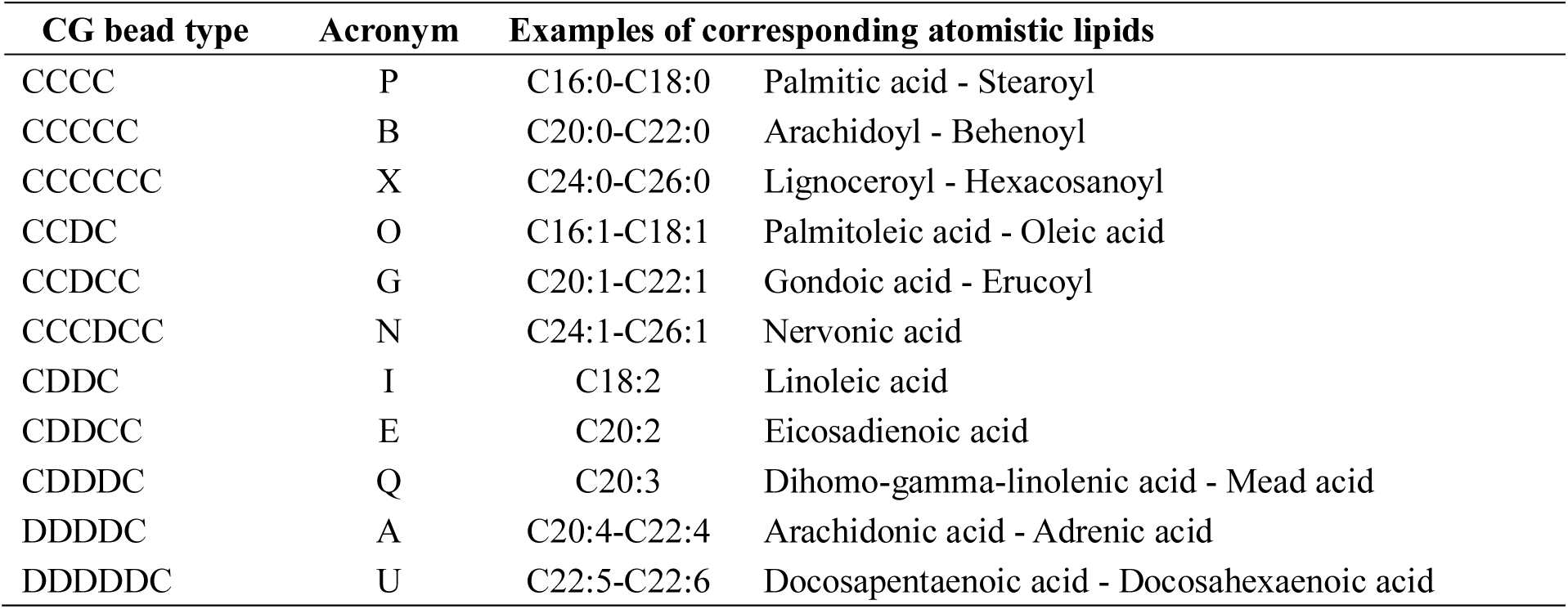
Summary of CG lipid tail types.

| **CG bead type** | **Acronym** | **Examples of corresponding atomistic lipids** |  |
|---|---|---|---|
| CCCC | P | C16:0-C18:0 | Palmitic acid - Stearoyl |
| CCCCC | B | C20:0-C22:0 | Arachidoyl - Behenoyl |
| CCCCCC | X | C24:0-C26:0 | Lignoceroyl - Hexacosanoyl |
| CCDC | O | C16:1-C18:1 | Palmitoleic acid - Oleic acid |
| CCDCC | G | C20:1-C22:1 | Gondoic acid - Erucoyl |
| CCCDCC | N | C24:1-C26:1 | Nervonic acid |
| CDDC | I | C18:2 | Linoleic acid |
| CDDCC | E | C20:2 | Eicosadienoic acid |
| CDDDC | Q | C20:3 | Dihomo-gamma-linolenic acid - Mead acid |
| DDDDC | A | C20:4-C22:4 | Arachidonic acid - Adrenic acid |
| DDDDDC | U | C22:5-C22:6 | Docosapentaenoic acid - Docosahexaenoic acid |

**Supplementary table 3.** Plasma membrane lipid composition.

| **Lipid tail sn-1** | **Lipid tail sn-2** | **Acronym** | **Inner leaflet count** | **Inner leaflet mole fraction** | **Outer leaflet count** | **Outer leaflet mole fraction** |
|---|---|---|---|---|---|---|
| **Phosphatidylcholine - PC** |  |  |  |  |  |  |
| CCCC | CCDC | POPC | 75 | 0.075 | 0 | 0.000 |
| CCDC | CCDC | DOPC | 7 | 0.007 | 0 | 0.000 |
| CCCC | CDDC | PIPC | 111 | 0.111 | 0 | 0.000 |
| CCCC | CDDCC | PEPC | 4 | 0.004 | 0 | 0.000 |
| CDDC | CDDC | DIPC | 0 | 0.000 | 263 | 0.263 |
| CCCC | DDDDC | PAPC | 18 | 0.018 | 0 | 0.000 |
| DDDDC | DDDDC | DAPC | 2 | 0.002 | 0 | 0.000 |
| CCCC | DDDDDC | PUPC | 4 | 0.004 | 0 | 0.000 |
|  |  | **Total** | **221** | **0.221** | **263** | **0.263** |
| **Phosphatidylethanolamine - PE** |  |  |  |  |  |  |
| CCCC | CCDC | POPE | 78 | 0.078 | 0 | 0.000 |
| CCDC | CCDC | DOPE | 26 | 0.026 | 0 | 0.000 |
| CCCC | CDDC | PIPE | 52 | 0.052 | 0 | 0.000 |
| CCCC | CDDDC | PQPE | 13 | 0.013 | 0 | 0.000 |
| CDDC | CDDC | DIPE | 0 | 0.000 | 56 | 0.056 |
| CCCC | DDDDC | PAPE | 72 | 0.072 | 0 | 0.000 |
| DDDDC | DDDDC | DAPE | 46 | 0.046 | 0 | 0.000 |
| CCCC | DDDDDC | PUPE | 26 | 0.026 | 0 | 0.000 |
| DDDDDC | DDDDDC | DUPE | 13 | 0.013 | 0 | 0.000 |
|  |  | **Total** | **326** | **0.326** | **56** | **0.056** |
| **Sphingomyelin - SM** |  |  |  |  |  |  |
| TCC | CCCC | DPSM<sup>a</sup> | 0 | 0.000 | 351 | 0.351 |
| TCC | CCCCCC | DLSM<sup>b</sup> | 0 | 0.000 | 351 | 0.351 |
|  |  | **Total** | **0** | **0.000** | **351** | **0.351** |
| **Phosphatidylserine - PS** |  |  |  |  |  |  |
| CCCC | CCDC | POPS | 21 | 0.021 | 0 | 0.000 |
| CCCC | CDDC | PIPS | 9 | 0.009 | 0 | 0.000 |
| CCCC | CDDDC | PQPS | 4 | 0.004 | 0 | 0.000 |
| CCCC | DDDDC | PAPS | 49 | 0.049 | 0 | 0.000 |
| DDDDC | DDDDC | DAPS | 2 | 0.002 | 0 | 0.000 |
| CCCC | DDDDDC | PUPS | 19 | 0.019 | 0 | 0.000 |
| DDDDDC | DDDDDC | DUPS | 2 | 0.002 | 0 | 0.000 |
|  |  | **Total** | **106** | **0.106** | **0** | **0.000** |
| **Glycolip - monosialotetrahexosylganglioside - GM1** |  |  |  |  |  |  |
| TCC | CCCC | DPG1 | 0 | 0.000 | 2 | 0.002 |
| TCCCC | CCCCCC | DXG1 | 0 | 0.000 | 1 | 0.001 |
| TCC | CCCDCC | PNG1 | 0 | 0.000 | 1 | 0.001 |
| TCCCC | CCCDCC | XNG1 | 0 | 0.000 | 1 | 0.001 |
|  |  | **Total** | **0** | **0.000** | **5** | **0.005** |
| **Glycolip - monosialodihexosylganglioside - GM3** |  |  |  |  |  |  |
| TCC | CCCC | DPG3 | 0 | 0.000 | 2 | 0.002 |
| TCCCC | CCCCCC | DXG3 | 0 | 0.000 | 1 | 0.001 |
| TCC | CCCDCC | PNG3 | 0 | 0.000 | 1 | 0.001 |
| TCCCC | CCCDCC | XNG3 | 0 | 0.000 | 1 | 0.001 |
|  |  | **Total** | **0** | **0.000** | **5** | **0.005** |
| **Phosphatidylinositol 4,5-bisphosphate - PI(4,5)P2** |  |  |  |  |  |  |
| CCCC | DDDDC | PAP2 | 50 | 0.050 | 0 | 0.000 |
|  |  | **Total** | **50** | **0.050** | **0** | **0.000** |
| **Ceramide - CER** |  |  |  |  |  |  |
| TCC | CCCC | DPCE | 2 | 0.002 | 2 | 0.002 |
| TCCCC | CCCCCC | DXCE | 1 | 0.001 | 1 | 0.001 |
| TCC | CCCDCC | PNCE | 1 | 0.001 | 1 | 0.001 |
| TCCCC | CCCDCC | XNCE | 1 | 0.001 | 1 | 0.001 |
|  |  | **Total** | **5** | **0.005** | **5** | **0.005** |
| **Lysophosphatidylcholine - LPC** |  |  |  |  |  |  |
| CCCC |  | PPC | 0 | 0.000 | 5 | 0.005 |
| CCDC |  | OPC | 0 | 0.000 | 2 | 0.002 |
| CDDC |  | IPC | 0 | 0.000 | 2 | 0.002 |
| DDDDC |  | APC | 0 | 0.000 | 2 | 0.002 |
| DDDDDC |  | UPC | 0 | 0.000 | 1 | 0.001 |
|  |  | **Total** | **0** | **0.000** | **12** | **0.012** |
| **Diacylglycerol - DAG** |  |  |  |  |  |  |
| CCCC | CCDC | PODG | 2 | 0.002 | 2 | 0.002 |
| CCCC | CDDC | PIDG | 2 | 0.002 | 2 | 0.002 |
| CCCC | DDDDC | PADG | 2 | 0.002 | 2 | 0.002 |
| CCCC | DDDDDC | PUDG | 1 | 0.001 | 1 | 0.001 |
|  |  | **Total** | **7** | **0.007** | **7** | **0.007** |
| **Cholesterol** |  |  |  |  |  |  |
|  |  | CHOL | 285 | 0.285 | 300 | 0.300 |
| **All lipid types total** |  |  | **1000** | **1.000** | **1004** | **1.000** |

**<sup>a</sup>DPSM corresponds to C16SM and is only present in the C16SM system.**
**<sup>b</sup>DLSM corresponds to C24SM and is only present in the C24SM system.**

